# *Mycobacterium tuberculosis* drives Nod2-dependent licensing of the inflammasome during *Aspergillus fumigatus* coinfection

**DOI:** 10.64898/2026.12.02.770815

**Authors:** Xiaochun Liang, Rachel Southern-Thomas, Alexiane Decout, Carlton Evans, Brian Robertson, Darius Armstrong-James

## Abstract

Pre-existing pulmonary tuberculosis (pTB) is the commonest risk factor for chronic aspergillosis globally, accounting for around 3 million cases annually^1,2^, yet the molecular mechanisms underlying this association remain poorly understood. Given the inflammatory, tissue-destructive changes seen in TB-associated pulmonary aspergillosis, we developed a sequential infection cellular model which revealed that *M. tuberculosis* reprograms macrophage responses towards an inflammatory state that promotes *A. fumigatus* survival. Through integrated transcriptomic and proteomic profiling, we identified NOD2 as a central regulatory hub linking mycobacterial priming to inflammasome activation and cytokine amplification during coinfection. We reveal a novel two-pathogen, two-step inflammasome activation process: *M. tuberculosis* primes NOD2-dependent transcriptional upregulation of inflammasome components (NLRP3, pro-IL-1β, pro-caspase-1), while subsequent *A. fumigatus* exposure triggers ROS production required for inflammasome assembly and caspase-1 activation. This was associated with synergistic secretion of IL-1β, increased pyroptotic cell death and enhanced intracellular microbial persistence. Muramyl dipeptide, the minimal NOD2 ligand of the mycobacterial cell wall, was sufficient to reproduce this priming in human macrophages. We therefore establish a novel paradigm wherein the NLRP3 inflammasome serves as a dual-pathogen sensor during mycobacterial-fungal sequential coinfection. Both genetic and pharmacological inhibition of NOD2 attenuated inflammasome activation, reduced macrophage death and restored antifungal control. Together, our study reveals NOD2 regulation as a therapeutic target underpinning excessive immunopathology in chronic pulmonary aspergillosis patients as a sequela of pulmonary tuberculosis.

## Main

Pulmonary tuberculosis (pTB) remains one of the most lethal infectious diseases worldwide, causing over 1.2 million deaths annually while leaving millions of survivors with residual lung pathology such as cavitation, fibrosis and chronic inflammation^1,2^. These structural and immunological sequelae strongly predispose individuals to secondary fungal infections, particularly evident in countries with endemic TB where exposure to opportunistic pathogens is frequent^3,4^. As a notable example, sequential infection with members of the *Aspergillus* genus, with *A. fumigatus* documented as the most predominant species, is an increasingly recognised complication of both active and treated TB^5,6^. A previous study reported that 17.5% of post-TB patients develop chronic pulmonary aspergillosis (CPA)^7^. Furthermore, longitudinal data show that the prevalence of CPA demonstrates a progressive increase throughout the course of tuberculosis treatment, rising from 9% to 13%, representing a substantial yet understudied global health burden^8^.

Innate immune defence against *M. tuberculosis* and *A. fumigatus* involves a highly coordinated response by alveolar macrophages, neutrophils, and dendritic cells that utilize a diverse array of pattern-recognition receptors (PRRs) including Dectin-1, TLRs, and NLR to sense specific microbial motifs ^2,9–11^. Among these immune cells, macrophages serve as the sentinel immunological cell type for both *M. tuberculosis* and *A. fumigatus* in the lung. *Aspergillus* conidia are recognized by C-type lectin receptors (CLRs), particularly Dectin-1, which binds fungal β-glucans and signals through Syk kinase to trigger NADPH oxidase-dependent ROS production and hyphal containment^12^. Beyond CLRs, fungal conidia and hyphae engage TLR2 and TLR4 alongside Dectin-1 to drive MyD88-dependent *NF-κB* activation, proinflammatory cytokine release and neutrophil recruitment. This recognition is both species- and morphotype-dependent. In mice, optimal macrophage activation and pulmonary neutrophil influx require TLR4 and TLR2, whereas human cells sense *A. fumigatus* via TLR2/TLR1^31,33^. Furthermore, conidial germination abolishes TLR4-mediated proinflammatory signalling, leaving hyphae - the predominant morphotype in chronic cavitary disease - to be recognised predominantly through TLR2^10,32^. Importantly, bacterial and fungal ligands can both signal via shared TLR–NF-κB axis, supplementing their distinct CLR and NLR inputs. Host defence against *M. tuberculosis* is characterized by specialized macrophage reprogramming, such as autophagy, via TLR2/TLR4 on the cell surface and intracellular NLRs^13^, leading to granuloma formation to contain the pathogen. A critical convergent pathway is NLRP3 inflammasome activation, which processes pro-IL-1β and induces pyroptotic cell death via gasdermin D (GSDMD) cleavage. Both *A. fumigatus* and *M. tuberculosis* independently trigger NLRP3 activation through distinct mechanisms: fungal germination and mycobacterial ESX-1-mediated membrane damage, respectively. While NLRP3-driven IL-1β production contributes to host defence against each pathogen individually, excessive or dysregulated inflammasome activation drives immunopathology in both aspergillosis and tuberculosis^14^.

During mycobacterial-fungal coinfection, macrophages are simultaneously exposed to a complex milieu of bacterial and fungal ligands, raising the possibility that there is complex interplay between the Dectin-1/Syk/CARD9^15,16^ and NOD2/RIP2^17,18^ cascades. Pairwise stimulation with purified NOD and C-type lectin receptor agonists can potentiate NF-κB-dependent proinflammatory output beyond that of either pathway alone^29^, but whether such integration occurs during infection with live pathogens, and whether it favours protection or immunopathology, is unknown. Of particular interest, understanding how mycobacterial infection reprograms macrophage fungal effector functions, and whether this contributes to hyperinflammation, fungal persistence or worsening tissue damage characteristic of chronic pulmonary aspergillosis is of central importance^19,20^.

Here, we identify *M. tuberculosis*-dependent NOD2 activation as a central upstream checkpoint for the subsequent fungal proinflammatory cytokine response characterised by excessive IL-1β secretion, loss of fungal control and pyroptotic cell death. Furthermore, therapeutic targeting of NOD2 signalling during sequential infection restrains hyperinflammation and necrotic cell death, enhancing control of fungal infection. Taken together, these observations identify a novel function of the inflammasome as a two-step sensor of mycobacterial-fungal superinfection that is intrinsically dependent on upstream NOD2 signalling.

## Results

### *A. fumigatus-M. tuberculosis* sequential infection induces a synergistic effect on IL-1β secretion and pyroptotic cell death in macrophages

To understand the mechanistic interplay between *M. tuberculosis* and *A. fumigatus* at a cellular level, we established a sequential infection model utilising murine bone-marrow derived macrophage (BMDMs). BMDMs were primed overnight with a severely attenuated *M. tuberculosis* strain (*SAM.tb*, MOI 0.5), then challenged with *A. fumigatus* strain CEA10 (MOI 2) for up to 24 hours. Experimental timelines for all four cellular models used in this study are summarized in Supplementary Fig. 1.

Bulk RNA-sequencing of wild-type (WT) C57BL/6 BMDMs subjected to *A. fumigatus* infection, *M. tuberculosis* infection or sequential coinfection revealed marked transcriptional remodelling. Hierarchical clustering demonstrated that coinfected macrophages clustered closely with *M. tuberculosis*-infected cells, indicating that mycobacterial pre-exposure establishes the predominant transcriptional program during early coinfection (Fig. 1A). This shared programme was dominated by NOD-like receptor, Toll-like receptor and NF-κB signalling together with cytokine- and inflammasome-associated terms. The 128 differentially expressed genes (DEGs) assigned to the NOD-like receptor signalling cluster resolved into subnetworks centred on pyroptotic inflammatory response, NLRP3 and NLRP1 inflammasome complexes and cellular response to interferon-β (Supplementary Fig. 2C-E). Despite this mycobacterial imprint, coinfection induced pronounced functional divergence: coinfected BMDMs exhibited significantly increased cytotoxicity by 24 h post-infection (hpi) compared with either mono-infection (Fig. 1B). CFU enumeration at 3 hpi showed reduced *A. fumigatus* clearance in coinfected BMDMs relative to *A. fumigatus* infection alone (Fig. 1C). This was not attributable to altered ingestion, as fungal uptake quantified by flow cytometry 0.5 h after challenge was unchanged between *A. fumigatus* single infection and coinfection and was unaffected by NOD2 inhibition (Supplementary Fig. 6A). Coinfected cells also produced more reactive oxygen species (ROS) than uninfected or *M. tuberculosis* singly infected controls (Fig. 1D), consistent with coordinate transcriptional induction of NADPH oxidase subunits and oxidative stress response genes (*Ncf2*, *Ncf4*, *Cyb5a*, *Sod2*, *Prdx1*, *Txnrd1*, *Nqo1*; Supplementary Fig. 2A); this elevated oxidative response nonetheless did not confer improved fungal killing. Gene Ontology analysis of coinfection-specific DEGs identified enrichment of Toll-like receptor signalling and inflammasome activation terms (Fig. 1E), and coinfection increased secretion of the caspase-1 p20 subunit and mature IL-1β (Fig. 1F, G). Sequential *A. fumigatus*-*M. tuberculosis* coinfection therefore drives hyperinflammation and cell death which is coupled from effective antifungal control.

To relate these transcriptional signatures to broader functional themes, we integrated transcriptomic and quantitative proteomic datasets. Shared Gene Ontology (GO) enrichment revealed concordant upregulation of innate immune activation, pattern-recognition receptor signalling and regulation of cell death at both levels in coinfected cells when compared to *A. fumigatus* mono-infection (Fig. 1H). Network analysis of genes associated with programmed cell death and IL-1 signalling showed a densely interconnected module in coinfected BMDMs (Fig. 1J), suggesting coordinated engagement of inflammasome machinery.

Western blotting confirmed increased expression of canonical inflammasome components in coinfected BMDMs, including NLRP3, ASC and pro-IL-1β (Fig. 1I). Quantification across independent biological replicates showed significant induction of NLRP3, total GSDMD and NOD2 relative to uninfected cells, with the greatest increases in coinfection (Supplementary Fig. 3A). Transcriptomic clustering identified a pyroptosis-associated gene signature comprising *Casp1*, *Casp4*, *Gsdmd*, *Il1b*, and *Nlrp3*, co-ordinately upregulated during coinfection (Fig. 1J-L); the 14 DEGs of the canonical inflammasome cluster formed a single densely connected network centred on *Gsdmd*, *Casp4* and *Pycard* (Supplementary Fig. 3C). Together, these data establish that *A. fumigatus-M. tuberculosis* sequential coinfection reprogrammes macrophages towards an inflammasome-dominated effector state characterised by excessive IL-1β and TNF release, elevated ROS production and pyroptotic cell death, without augmentation of antifungal killing.

**Figure 1:**
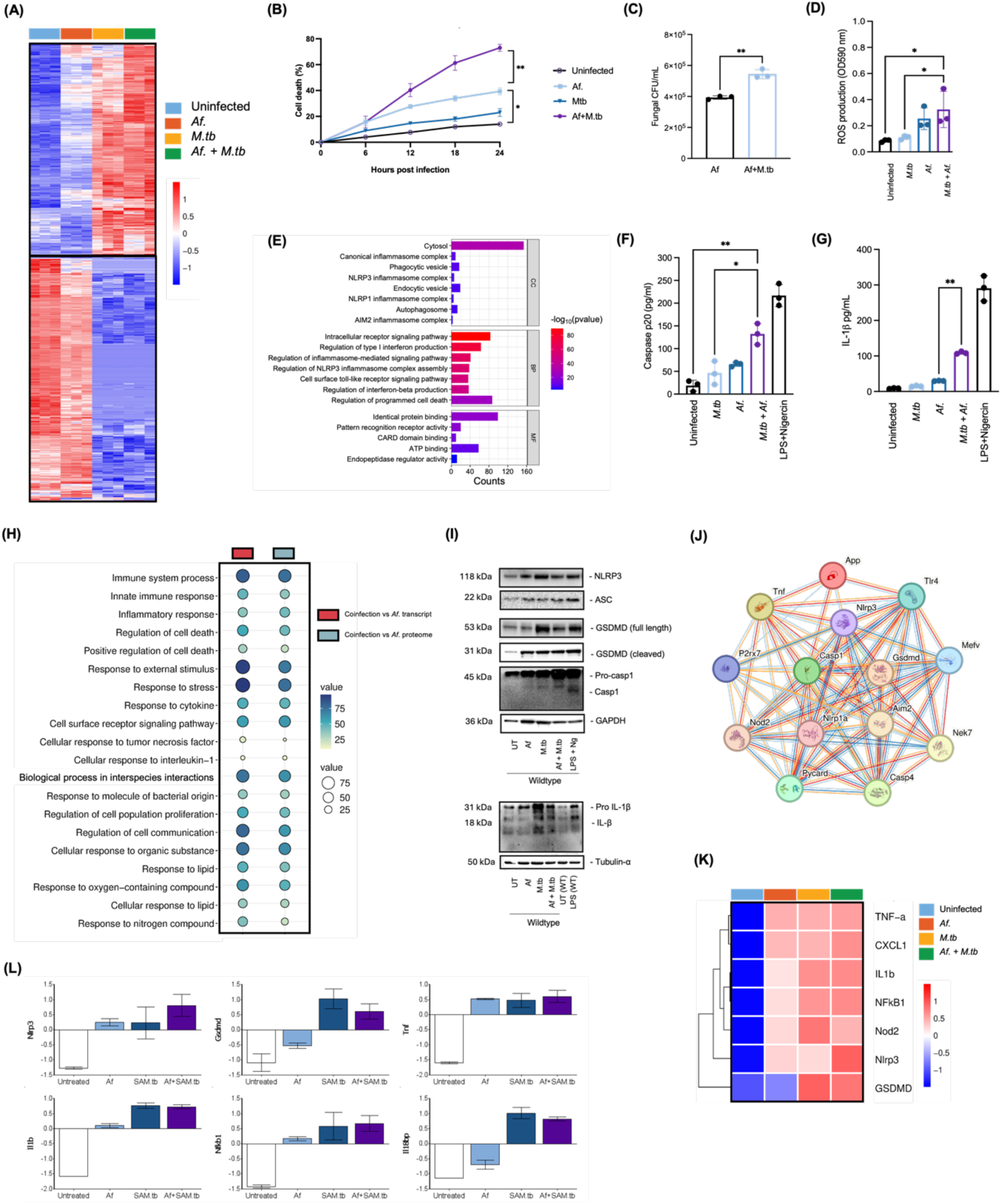
*A. fumigatus-M. tuberculosis* sequential coinfection upregulates IL-1β secretion synergistically and induces cell death in BMDMs. BMDMs were exposed to *M. tuberculosis* MOI2 overnight and then challenged with CEA10 *A. fumigatus* MOI 2 infection for 0-24h. Cell lysates were collected at different time points and analysed. (A) Heatmap showing differentially expressed genes (DEGs) for different infection status after Kruskal Wallis test. (B) BMDMs cell death percentage measured over 24hpi using LDH assay. OD measured at 450nm. (C) The effect of mycobacteria on fungal survival 3hpi assessed with fungal CFU quantification. (D) BMDMs ROS production 3hpi. (E) Representative GO analysis of 294 selected DEGs related to innate immune response from (A). (F) Level of caspase p20 subunit and (G) IL-1β were quantified using ELISA, 3 biological replicates with 3 technical replicates, one way ANOVA analysis, p < 0.05 indicates statistically significant. (H) Bubble plot of shared GO enrichment terms for DEGs from Coinfection vs. *A. fumigatus* single infection t-test comparison. (I) Western blot of inflammasome pathway component 6hpi. (J) STRING network of NLRP3 inflammasome and IL-1β associated genes from 294 selected DEGs related to innate immune response. (K-L) Relative expression of DEGs associated with pyroptosis. CC, cellular component; BP, biological process; MF, molecular function. 3 biological triplicates and group mean ± SD are shown. \**p <* 0.05, \*\**p <* 0.01, by one-way ANOVA (D, F, G), two-way ANOVA (B) or two-sided unpaired t-test (C), Network plot J created in STRING database.

### NOD2 as a central regulator of coinfection-induced inflammatory networks

We next performed KEGG enrichment analysis on transcriptomic and proteomic datasets using Welch’s t-test pairwise comparisons of each infection condition (*A. fumigatus*, *M. tuberculosis*, or *M. tuberculosis* + *A. fumigatus*) against untreated controls. Significantly enriched pathways from each comparison were then visualized using Venn diagrams to delineate overlapping and unique pathway signatures. This revealed substantial overlap: 17 pathways were commonly shared across all three infection conditions at the transcript level, while at the protein level, 47 pathways showed concordant regulation (Fig. 2A). Bubble plot visualization of these shared KEGG pathways highlighted prominent enrichment of NOD-like receptor signalling, TNF signalling, NF-kB signalling, C-type lectin receptor and Toll-like receptor signalling at both transcript and protein levels across all infection states (Fig. 2B). Strikingly, the NOD-like receptor signalling pathway exhibited consistent upregulation across all pairwise comparisons, including coinfection versus single infection and single infection versus untreated controls. Besides, KEGG enrichment analysis of the 5,893 unfiltered DEGs identified across infection conditions in wild-type BMDMs returned the same pathway among the top significantly enriched terms (Fig. 2C). That this enrichment held in the full, unfiltered DEG set points to a robust role for NOD2 signalling in the host response and positions NOD2 as a central regulatory candidate that may integrate signals from both *M. tuberculosis* and *A. fumigatus*.

Whilst RNA-Seq profiling showed only modest differences in *Nod2* transcript abundance across conditions (Fig. 2D left), reporter cell line analysis revealed that NOD2 signalling was almost entirely dependent on *M. tuberculosis* rather than *A. fumigatus* (Fig. 2D right). Functional interrogation using a NOD2-expressing HEK reporter line, which provides a readout of receptor activation rather than expression, revealed a strict mycobacterial dependency: *M. tuberculosis* lysate induced approximately 4-fold NF-κB activation, whereas *A. fumigatus* elicited no detectable NOD2 signalling, and co-stimulation with both was indistinguishable from mycobacterial ligand alone (Fig. 2D right). To delineate receptor-specific engagement, HEK-based reporter data (Fig. 2G) confirmed Dectin-1 activation by *A. fumigatus* and TLR2 activation by *M. tuberculosis*.

At the protein level, immunoblots demonstrated a robust increase in total NOD2 expression following *M. tuberculosis* mono-infection, with further accumulation in coinfected BMDMs (Fig. 2F, Supplementary Fig. 3A). The same lysates showed a parallel, mycobacteria-driven increase in the C-type lectin receptors Dectin-2 and DC-SIGN that was maintained during coinfection in wild-type but not in *Nod2*^-/-^ BMDMs, although neither change reached statistical significance across three biological replicates (Supplementary Fig. 3B). To resolve NOD2 induction at single-cell resolution, we employed flow cytometry. The frequency of NOD2⁺ human alveolar macrophages increased following *M. tuberculosis* single infection and *A. fumigatus*-*M. tuberculosis* sequential coinfection relative to untreated cells (Fig. 2E). NOD2 upregulation was accompanied by increased surface TLR2 expression: the frequency of TLR2⁺ BMDMs rose from approximately 40% to 70% following stimulation with the mycobacterial NOD2 ligand muramyl dipeptide (MDP) (Supplementary Fig. 4C). This coupling was also evident across the transcriptome. NLR and TLR core pathway genes were strongly positively correlated (mean |ρ| = 0.59 across 12 wild-type samples versus 0.46 for randomly matched gene sets, empirical P = 0.001), with *Nod1*, *Nod2*, *Ripk2*, *Nlrp3* and *Casp1* co-varying with *Tlr2*, *Tlr4*, *Myd88* and *Ticam1* (Supplementary Fig. 4D). Composite NLR- and TLR-pathway scores were tightly correlated across all wild-type samples (r = 0.93, P = 1.6 × 10^-5^) and were highest in the coinfected condition (Supplementary Fig. 4E). Mycobacterial NOD2 sensing therefore expands the macrophage population co-expressing both receptors, consistent with a feed-forward circuit that primes responsiveness to a subsequent fungal encounter.

Collectively, these data define two distinct functions for NOD2. First, mycobacterial priming through NOD2 reprograms the macrophage, and this occurs during *M. tuberculosis* single infection as well as coinfection. Second, NOD2 additionally acts as a key regulatory portal to amplify inflammatory and inflammasome-driven effector responses at the post-transcriptional level upon subsequent encounter of *A. fumigatus*.

**Figure 2.**
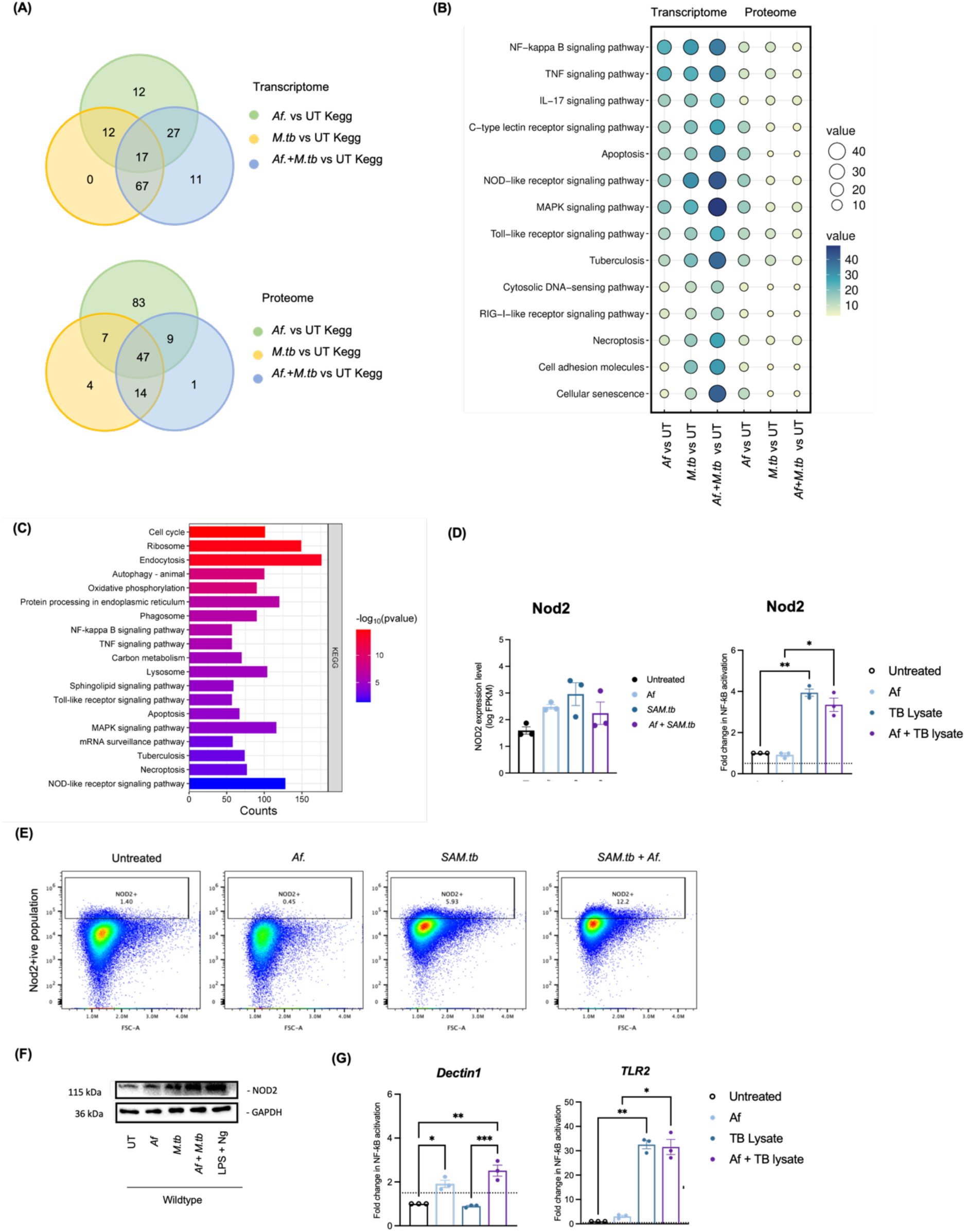
BMDMs multi-omics analysis identifies NOD2 regulatory role in both *A. fumigatus* and *M. tuberculosis* infection. (A) Venn diagram of identified KEGG pathway at mRNA transcript level (top) and protein (bottom) level among different infection status (*A. fumigatus* Green, *M. tuberculosis* yellow, *A. fumigatus+M. tuberculosis* blue). (B) Representative bubble plot of KEGG pathway shared among all infection statuses at transcript and protein level. (C) KEGG pathway analysis of 5893 DEGs among infections in wild-type BMDMs. (D) Relative NOD2 transcript abundance in BMDMs by mRNA (left) and NF-κB activation in HEK-NOD2 cells (right). (E) Representative flow cytometry plots of NOD2+ frequency in alveolar macrophages. (F) Western blot of NOD2 protein during infections in wild-type BMDMs. (G) NF-κB activation in Dectin-1 and TLR2 reporter cells post live *A. fumigatus*, TB lysate and co-treatment. 3 biological replicates with 3 technical replicates, one way ANOVA analysis, p< 0.05 indicates statistically significant. Data are of technical triplicates from 3 biological independent experiments (n=3) (A-D, G). \**p <* 0.05, \*\**p <* 0.01, by one-way ANOVA. Data are presented as group means ± SEM (D, G).

### The inflammatory response to *A. fumigatus-M. tuberculosis* sequential coinfection is NOD2-dependent in BMDMs

To directly test the importance of NOD2 in coinfection pathology, we compared responses between wild-type (WT) and *NOD2*^⁻/⁻^ BMDMs using the sequential coinfection model (Fig. 3A). Specifically, *NOD2*^⁻/⁻^ BMDMs exhibited significantly reduced LDH release for *A. fumigatus* single infection and after sequential coinfection across all timepoints, together with improved anti-fungal control (Fig. 3B, C). The reduction in fungal burden in *Nod2*^-/-^ cells reached significance only in the mycobacterial-primed conditions - after priming with either *M. tuberculosis* or BCG - and not after *A. fumigatus* infection alone, indicating that NOD2-driven inflammation impairs fungal clearance specifically in the context of prior mycobacterial exposure (Fig. 3C, left panel). Pharmacological NOD2 inhibition with GSK717 likewise lowered fungal burden (Fig. 3C, right panel). In addition, we observed that IL-1β cleavage was predominantly mycobacteria-dependent and synergised in the presence of *A. fumigatus* (Fig. 3D). Loss of NOD2 profoundly attenuated coinfection-induced inflammation (Fig. 3D-E).

In parallel, ROS production, an established upstream trigger of NLRP3 inflammasome assembly, was also significantly impaired in *NOD2*⁻/⁻ cells (Fig. 3F). Consistent with reduced inflammasome activation, IL-1β secretion and NLPR3 expression were diminished in *NOD2*⁻/⁻ coinfected macrophages (Fig. 3 E). Taken together, these results are indicative of NOD2 and *M. tuberculosis*-dependent synergistic activation of the inflammasome during sequential infection.

To comprehensively map NOD2-dependent programmes, we compared WT and *Nod2*^-/-^ BMDMs under coinfection conditions. Quantitative proteomics identified widespread downregulation in *Nod2*^-/-^ coinfected cells (fold change ≥ 2, p < 0.05, Welch’s t-test), indicating extensive NOD2-dependent induction (Fig. 3G). Heatmap visualisation revealed coordinate suppression of key inflammasome components (*Nlrp3*, *Casp1*, *Casp4*, *Il1b*), pyroptosis-associated effectors and inflammatory cytokines (*Tnf*, *Il6*, *Cxcl1*, *Cxcl3*) in the absence of NOD2 (Fig. 3J). Consistent with this, GO enrichment and KEGG pathway analysis of the differentially abundant proteins between coinfected and *A. fumigatus*-infected *Nod2*^-/-^ BMDMs returned only housekeeping categories - ribosome, metabolic pathways, oxidative phosphorylation and lysosome - with no enrichment of terms related to the NLRP3 inflammasome or to inflammation (Fig. 3H, I). In *Nod2*⁻/⁻ cells, *A. fumigatus* infection changed the abundance of 82 proteins relative to untreated *Nod2*⁻/⁻ macrophages, but these were dominated by extracellular matrix and cell adhesion components rather than innate immune effectors (Supplementary Fig. 5B, C), indicating that the loss of inflammasome signalling is specific to NOD2 rather than a generalised failure to respond. The same hierarchy was evident at the whole-proteome level: the 118 proteins distinguishing coinfected wild-type from coinfected *Nod2*^⁻/⁻^ BMDMs were maximal in wild-type coinfection and remained low across every knockout condition (Supplementary Fig. 5A).

Together, these data establish NOD2 as a vital regulator orchestrating inflammasome activation, cytokine amplification, and pyroptotic cell death during *A. fumigatus*-*M. tuberculosis* coinfection.

**Figure 3.**
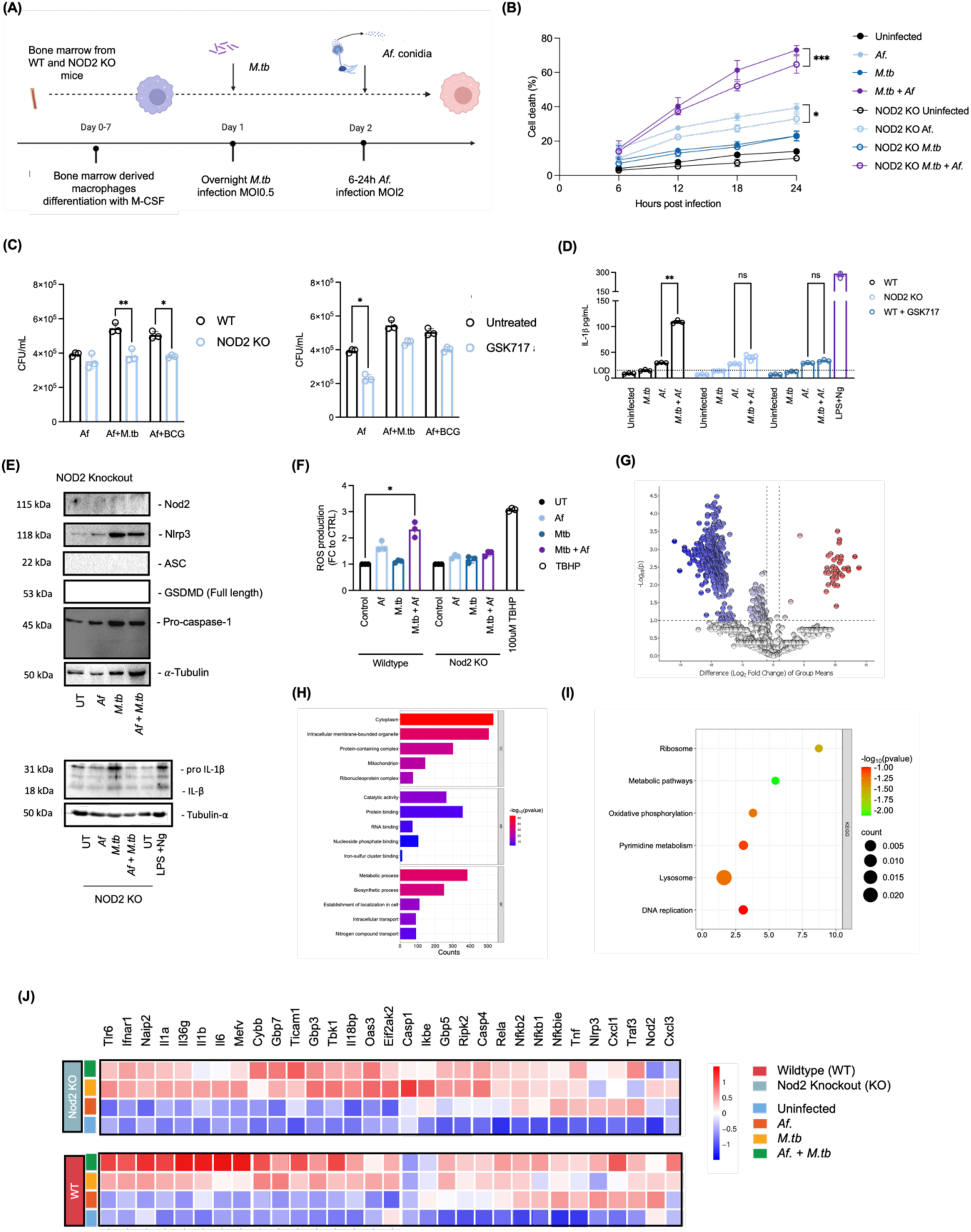
The inflammatory response to *A. fumigatus-M. tuberculosis* sequential coinfection is NOD2-dependent in BMDMs. (A) Experimental design for BMDMs infection *in vitro*. (B) BMDMs cell death percentage measured over 24hpi using LDH assay. OD measured at 450nm. (C) The effect of NOD2 KO and NOD2 inhibition on fungal survival 3hpi assessed with CFU quantification. (D) Level of IL-1β was quantified using ELISA, 3 biological replicates with 3 technical replicates, one way ANOVA analysis, p< 0.05 indicates statistically significant. (E) Western blot assessment of *Nod2* knockout BMDMs lysate for NLRP3 pathway components. (F) ROS quantification 3hpi in WT and NOD2 KO groups; TBHP, tert-butyl hydroperioxide. (G) Volcano plot of DEPs in *Nod2* knockout coinfection vs *Nod2* knockout *A. fumigatus*. (H-I) GO enrichment and KEGG pathway analysis of DEPs from (G). (J) Representative heatmap of downregulated DEGs associated with innate immunity and pyroptosis. Technical triplicates from 3 biological experiments (n=3) and group mean ± SEM are shown. \**p <* 0.05, **p < 0.01, ***P ≤ 0.001 by one-way ANOVA (C, D, F), or two-way ANOVA (B), A schematic created in Biorender (LINK https://app.biorender.com/illustrations/6890c40665bd42e7de23e418).

### *A. fumigatus-M. tuberculosis* sequential coinfection reproduces hyperinflammatory pathology in human macrophages and is phenocopied by the mycobacterial MDP

To confirm the translarion relevance of these findings, we assessed coinfection responses in primary human monocyte-derived macrophages (MDMs) and bronchoalveolar lavage-isolated alveolar macrophages (AMs) - the physiologically relevant effector population in the human lung. Using live *M. tuberculosis* (MOI 0.5) infection followed by *A. fumigatus* CEA10 (MOI 2) challenge, we recapitulated key features of the coinfection pathology observed in murine BMDMs.

In human MDMs, sequential infection induced significant cytotoxicity, robust IL-1β secretion, and elevated caspase-1 p20 release at 24 hpi (Fig. 4A-B). Sequential infection also impaired early antifungal control as evidenced by higher intracellular *A. fumigatus* CFUs at 3 h in coinfected MDMs compared with *A. fumigatus* alone (Fig. 4C). Fungal uptake at 1h was unchanged between conditions, indicating that the elevated burden at 3h reflects impaired intracellular killing rather than increased ingestion. Microscopic analysis of dsRed-expressing *A. fumigatus* revealed that coinfection promoted intracellular germination at 6 hpi - a marker of failed containment (Fig. 4G). NOD2 inhibition during coinfection of MDMs reduced cytotoxicity and IL-1β secretion and restored early fungal killing (Supplementary Fig. 6B-D). Correlative experiments in primary human AMs yielded concordant results: coinfection increased cytotoxicity (Fig. 4D) and IL-1β secretion (Fig. 4E), and impaired fungal control, with increased intracellular *A. fumigatus* survival relative to *A. fumigatus* infection alone (Fig. 4F), again without a change in uptake; flow cytometric quantification of DsRed-*A. fumigatus* and eGFP-*M. tuberculosis* confirmed comparable fungal association across conditions in AMs (Supplementary Fig. 6E). Together, these data establish that the synergistic hyperinflammatory, fungal-permissive mycobacterial phenotype defined in murine BMDMs is conserved in primary human macrophages including alveolar lineages.

Muramyl dipeptide (MDP) is the minimal peptidoglycan motif of the mycobacterial cell wall and the canonical ligand for NOD2. Notably, MDP alone was sufficient to recapitulate the inflammatory phenotype elicited by live *M. tuberculosis* during co-stimulation. Co-stimulation of MDMs with MDP and *A. fumigatus* synergistically drove IL-1β secretion and upregulated NOD2, GSDMD and pro-caspase1 expression (Fig. 4H, I). In addition, MDP pre-treatment impaired fungal clearance at 3 hpi, and this defect was reversed by the NOD2 inhibitor GSK717 to levels comparable to *A. fumigatus* single infection (Fig. 4J). Consistent with a detrimental host response, MDP pretreatment also increased cell death in MDMs at 24 h after *A. fumigatus* infection (Fig. 4K)

**Figure 4:**
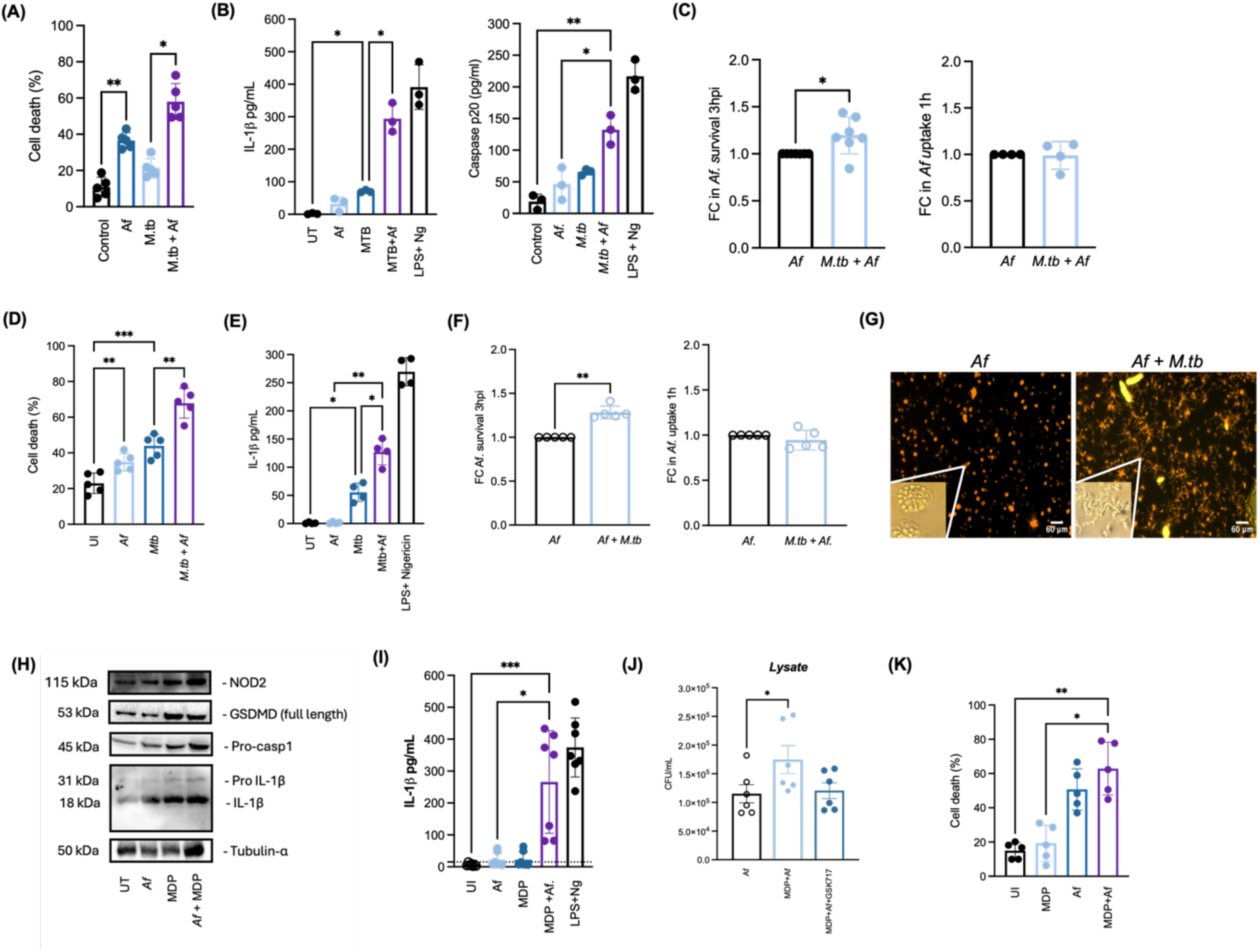
Increased inflammatory profile in MDMs and BAL-isolated alveolar macrophages (cell death, cytokines and intracellular fungal survival) post *A. fumigatus-M. tuberculosis* sequential coinfection. MDP recapitulates the inflammatory phenotype elicited by live M. tuberculosis during co-stimulation. Live infection of MDMs and AMs with *M. tuberculosis* MOI0.5 overnight. On the following day, performed CEA10 *A. fumigatus* MOI 2 infection. (A) MDMs percentage cell death measured at 24hpi using LDH assay. OD measured at 450nm. (B) Level of IL-1β and caspase p20 subunit were quantified using ELISA, 3 biological replicates with 3 technical replicates, one way ANOVA analysis, p< 0.05 indicates statistically significant. (C) The effect of mycobacteria on fungal uptake 1hpi and survival 3hpi assessed with CFU quantification. Parallel readout of AMs infection, cell death (D), IL-1β (E), fungal uptake and fungal survival (F). (G) Representative image of dsRED *A. fumigatus* germination 6hpi in MDMs during single and coinfection. Stimulation of MDMs with 1 ug/mL MDP for 2h followed by *A. fumigatus* MOI2 challenge. (H) Western blot assessment of MDMs lysate for NLRP3 inflammasome components. (I) Level of IL-1β was quantified using ELISA. (J) The effect of MDP on fungal survival 3hpi assessed with CFU quantification. (K) MDMs percentage cell death measured at 24hpi using LDH assay. OD measured at 450nm. 3-7 biological replicates with 3 technical replicates, one way ANOVA analysis, p< 0.05 indicates statistically significant.

### *A. fumigatus-M. tuberculosis* coinfection amplifies the monocyte inflammasome activation in an *ex vivo* human whole blood and is reversed by IL-1R blockade

To further assess the functional effects of sequential infection on inflammasome activation at a systems level, we developed a novel *ex vivo* human whole blood model. Whole blood from healthy donors was stimulated with *M. tuberculosis* (MOI 0.1), *A. fumigatus* CEA10 conidia (MOI 0.5), or both simultaneously, and analysed by multiparameter flow cytometry at 6 hpi. The full gating strategy used to resolve all circulating leukocyte populations is shown in Supplementary Fig. 7A. Monocytes were identified within the CD15^-^ gate as CD14⁺ events following exclusion of doublets, granulocytes and lymphocytes (Fig. 5A).

Consistent with the cytotoxicity observed in BMDMs, MDMs and AMs, monocyte viability fell after single infection with either pathogen and was further reduced during coinfection (Fig. 5B). Cytokine quantification in whole blood supernatants showed that coinfection elevated secretion of IL-1β and TNF (Fig. 5C). Neutrophils behaved differently: survival fell with *A. fumigatus* and was lowest during coinfection, whereas *M. tuberculosis* alone had no effect, and neutrophils were infected almost exclusively by *A. fumigatus* (Supplementary Fig. 7B, D). The proportion of IL-1β⁺ neutrophils was unchanged (Supplementary Fig. 7C), indicating that the additional IL-1β derives from other populations. Leukocyte frequencies were otherwise preserved apart from a reduction in NK cells (Supplementary Fig. 7G, H).

To establish whether this amplification was monocyte-intrinsic, we performed intracellular staining for IL-1β together with NOD2. The frequency of IL-1β⁺ monocytes increased in a mycobacteria-dependent manner during *M. tuberculosis* single infection and during coinfection relative to unstimulated blood (Fig. 5D). Quantification across donors confirmed significant upregulation of IL-1β, DC-SIGN and caspase-1 within the monocyte subset; NOD2⁺ monocyte frequency followed the same trend but did not reach significance across donors (Fig. 5E). The NOD2-IL-1β axis defined in BMDMs is therefore reproducible in primary human monocytes in an *ex vivo* whole blood model, and monocytes constitute the dominant cellular source of the amplified IL-1β response.

We next asked whether the two nodes of this pathway, NOD2 upstream and IL-1 receptor signalling downstream, are pharmacologically tractable in the most disease-relevant human cell type. In alveolar macrophages isolated from the bronchoalveolar lavage fluid of lung transplant recipients, pre-treatment with GSK717 (5 μM) or the recombinant IL-1 receptor antagonist anakinra (10 μg/ml) before coinfection reduced cytotoxicity (Fig. 5F) and reduced the synergistic IL-1β response (Fig. 5G), with minimal effect on responses to mono-infection. Critically, both interventions restored early antifungal control, lowering intracellular *A. fumigatus* burden at 3 hpi (Fig. 5H). Immunoblotting of alveolar macrophage lysates confirmed that anakinra reduced accumulation of NOD2, NLRP3 and pro-caspase-1 during coinfection (Supplementary Fig. 6F). That IL-1 receptor blockade which acts downstream of IL-1β secretion, is sufficient to restore fungal killing indicates that autocrine and paracrine IL-1R signalling sustains a feed-forward loop that actively diverts macrophage effector capacity, rather than IL-1β serving merely as a biomarker of inflammasome activation. Collectively, these data validate pharmacological NOD2 inhibition and IL-1 receptor blockade as a strategy to decouple detrimental hyperinflammation from protective antifungal responses in human macrophages.

**Figure 5:**
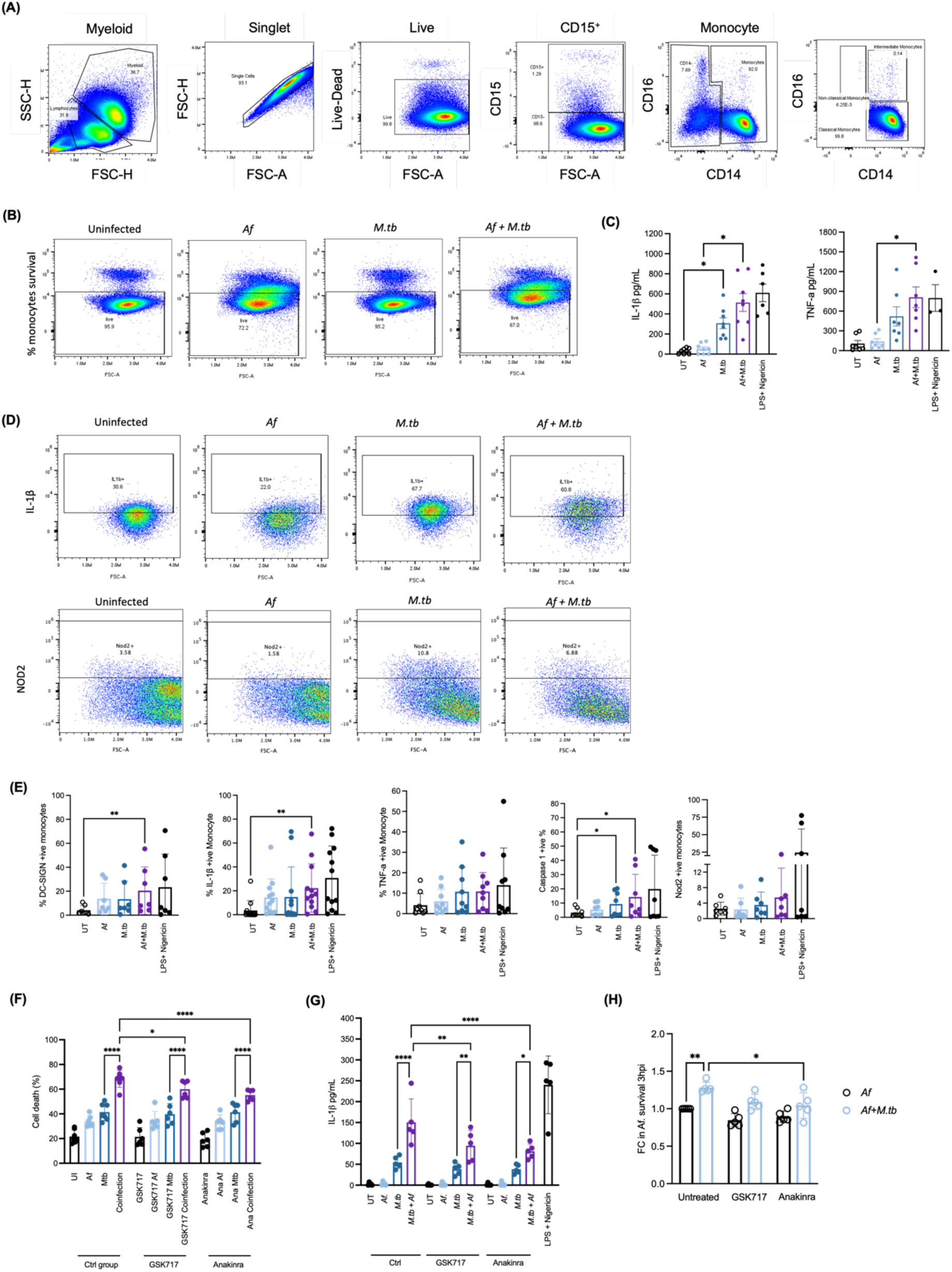
*A. fumigatus-M. tuberculosis* coinfection significantly amplifies monocyte-specific pro-inflammatory response in whole blood. Similar synergistic inflammatory profile in alveolar macrophage is restored with therapeutic blockage of NOD2 with GSK717 and anakinra (IL-1R antagonist). Immunophenotype of whole blood was screened 6h post *A. fumigatus.* and *M. tuberculosis* infection*. (*A) Gating strategy for identification of monocyte from whole blood. (B) Reduced monocyte viability post single and coinfection. (C) Elevated cytokine production in whole blood. (D) Representative dot plot for Increased expression of IL-1β and NOD2 in monocyte subset post infection. (E) Quantification of innate immune receptor and cytokines from FACS assay in monocyte subset. Parallel readout of AMs infection with GSK717 and anakinra administration, cell death (F), IL-1β (G), fungal survival (H). 3-6 biological replicates with 3 technical replicates, one way ANOVA analysis, p< 0.05 indicates statistically significant.

We therefore tested whether this inflammatory loop could be interrupted in whole blood. Pre-treatment of healthy donor blood with anakinra before coinfection reduced the frequency of IL-1β⁺ monocytes (Fig. 6A, B) and lowered IL-1β and TNF concentrations in whole blood supernatants to levels comparable with *M. tuberculosis* mono-infection (Fig. 6C). Immunoblotting of whole blood lysates showed a corresponding reduction in NOD2, pro-caspase-1 and cleaved caspase-1, together with a marked loss of pro-IL-1β accumulation during coinfection (Fig. 6D), demonstrating that IL-1R blockade limits not only cytokine output but IL-1β processing and the amplification of inflammasome assembly itself. Together, these data establish that the NOD2-licensed, IL-1β-driven inflammasome circuit identified in murine and human macrophage culture is operative in primary human monocytes within whole blood, and that it is therapeutically tractable exploiting clinically available IL-1 receptor antagonism.

**Figure 6:**
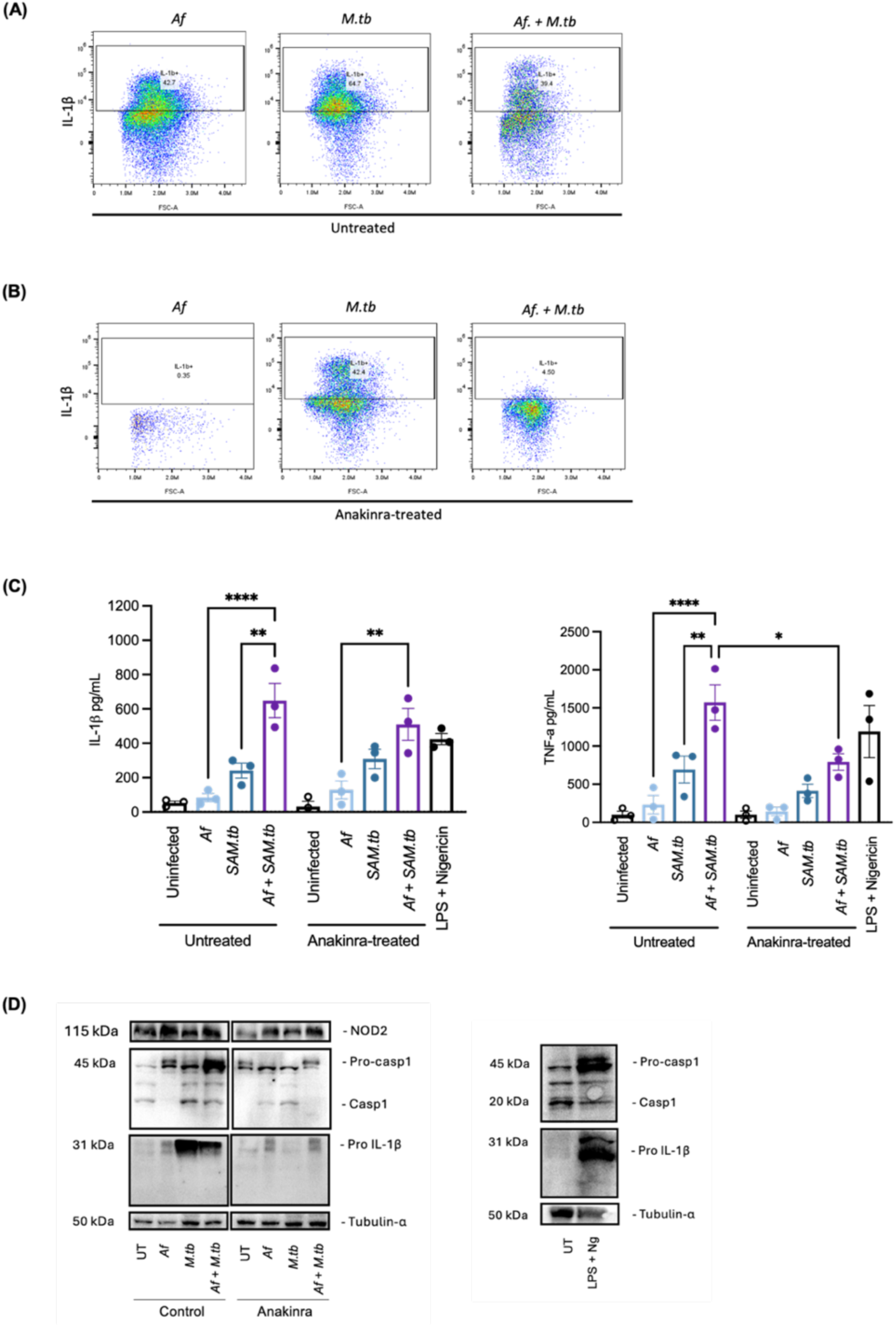
Anakinra reduced synergistic cytokine production and pyroptosis cell death in whole blood from healthy donors 6h post coinfection. (A-B) Representative dot plots of IL-1β positive monocyte population from untreated and anakinra pre-treated groups. (C) IL-1β were quantified using ELISA, 3 biological replicates with 3 technical replicates. (D) Western blot assessment of whole blood lysate for NLRP3 inflammasome pathway components.

## Discussion

Chronic pulmonary aspergillosis is an increasingly recognised complication of tuberculosis, yet its immunological underpinnings have remained largely undefined. The burden is substantial: 10.7 million tuberculosis cases and 1.23 million deaths in 2024^1^, and approximately 1.84 million CPA cases with 340,000 attributable deaths annually^7^. Despite antifungal therapy, CPA mortality is 15% at one year and 32% at five years^34^, and no host-directed therapy is currently available. Here, we show that prior mycobacterial exposure actively reprogrammes macrophage inflammatory responses rather than simply creating structural permissiveness in the lung for fungal colonisation. Through an integrated transcriptomic, proteomic and functional approach, we demonstrate that *M. tuberculosis* establishes a NOD2-dependent transcriptional priming state that drives hyperinflammatory NLRP3 inflammasome execution and impairs antifungal clearance upon subsequent *A. fumigatus* challenge. Pharmacological inhibition of NOD2 reversed these effects in both murine and primary human macrophages, identifying a host-directed therapeutic strategy for a high-mortality complication.

A central finding of this work is that coinfection-associated hyperinflammation is mechanistically distinct from the sum of mono-infections. Coinfected macrophages adopt a transcriptional programme dominated by mycobacterial priming, yet their functional output, IL-1β secretion, pyroptotic death, and fungal persistence, diverges markedly from either mono-infection. This uncoupling of transcriptional identity from functional effector state reflects a priming-and-trigger architecture analogous to the canonical two-signal model of NLRP3 activation, now operating across sequential pathogen encounters. The mycobacterial ligand-driven NOD2/RIP2-NF-κB axis provides a potent Signal 1, transcriptionally licensing the inflammasome. *A. fumigatus*, in turn, engages Dectin-1/Syk signalling - a well-established driver of macrophage ROS production - and our observation of increased Dectin-1 activation alongside elevated ROS points to oxidative stress as the Signal 2 driving full NLRP3 assembly, although this remains to be directly confirmed via ROS blockade^21^. Critically, neither signal alone recapitulates the magnitude of inflammasome output observed during coinfection, explaining how each pathogen individually triggers a controlled inflammatory response yet together produce a pathological cytokine storm.

The identification of NOD2 as a central regulatory hub at this intersection is mechanistically coherent and clinically significant. NOD2 is canonically characterised as an intracellular sensor of mycobacterial muramyl dipeptide (MDP)^22^, but our multi-omic analysis reveals it as a broader integrating node that amplifies macrophage responsiveness across pathogen classes This integration operates at the level of the sensing apparatus as a whole: NLR and TLR core pathway genes were tightly co-regulated across the transcriptome, mycobacterial priming expanded the TLR2⁺ macrophage population, and Dectin-2 and DC-SIGN were co-ordinately induced in a NOD2-dependent manner. Reporter assay confirmed mycobacterial sensing through TLR2 and NOD2 and *A. fumigatus* recognition via Dectin-1, suggesting that crosstalk between these PRRs contributes to the amplified inflammation during coinfection.

That MDP alone reproduces the priming activity of live *M. tuberculosis* has mechanistic and clinical implications. Mycobacterial licensing requires neither viable bacilli nor ESX-1-dependent membrane damage: a single conserved peptidoglycan motif acting through NOD2 suffices. When we combined mycobacterial whole organism or MDP with whole fungal lysate in our reporter assay, *A. fumigatus* added nothing to mycobacterial ligand alone, ruling out a direct synergistic effect on NOD2, indicative that the synergy lies downstream of receptor engagement - the reporter line has neither an inflammasome nor the Dectin-1/Syk/NADPH oxidase axis through which *A. fumigatus* signals. Comparable potentiation between NOD and C-type lectin receptor agonists with purified ligands mechanistically underpins these findings^29^. Clinically, peptidoglycan persists in tissue after mycobacterial viability is lost, explaining why CPA risk continues to rise during and after successful anti-tuberculous therapy^8^. Mycobacterial MDP is N-glycolylated, making it a more potent NOD2 agonist than the N-acetylated form of most other bacteria^35^. Although MDP has not been quantified in post-treatment lung, PET-CT lesion activity and *M. tuberculosis* mRNA persist after culture-confirmed cure^38^, and BCG induces NOD2-dependent monocyte reprogramming lasting 3-12 months^36,37^. Residual peptidoglycan could therefore sustain a licensed, inflammasome-primed alveolar macrophage pool long after bacteriological cure, priming exaggerated responses to subsequently inhaled conidia.

A paradoxical finding was that coinfection produces elevated ROS yet impaired fungal killing. NADPH oxidase activity is conventionally fungicidal through phagosomal oxidative burst; our data indicate that during coinfection, this activity is outweighed by its effect on NLRP3 inflammasome assembly, driving pyroptotic cell death rather than conidial clearance^24^. Restoration of antifungal control by NOD2 inhibition without abrogating ROS production supports the interpretation that NOD2 governs a specific inflammatory programme that diverts macrophage effector capacity away from fungal killing.

Translational validation strengthens the clinical relevance: monocyte-derived macrophages and bronchoalveolar lavage-isolated alveolar macrophages recapitulated the coinfection phenotype and responded concordantly to chemical inhibition of NOD2 with GSK717. Critically, NOD2 inhibition suppressed intracellular *A. fumigatus* germination in human alveolar macrophages, a finding of direct clinical significance given that germination marks the transition to tissue-invasive growth. Extending these findings to whole blood addresses a key limitation of the macrophage culture, where monocytes encounter pathogens without plasma opsonins, complement or other leukocytes. Coinfection still drove coordinate upregulation of IL-1β and inflammasome components in monocytes, and the amplified output was monocyte-restricted rather than a generalised leukocyte response. Neutrophil survival fell with *A. fumigatus* and was lowest during coinfection, yet *M. tuberculosis* alone had no effect and IL-1β⁺ neutrophil frequency was unchanged, indicating a cytokine-mediated bystander effect rather than direct sensing. This is relevant because neutrophils are the principal effectors against hyphae^39,40^ - the dominant morphotype in chronic infection, and IL-1 sustains their recruitment and viability in the airway^41,42^. Whether coinfection compromises neutrophil anti-hyphal function during secondary aspergillosis warrants investigation.

Between the two interventions, anakinra carries the greater immediate translational relevance. GSK717 acts upstream of inflammasome assembly, anakinra acts downstream of IL-1β release; both restored antifungal control, indicating that the containment defect is actively sustained by a self-reinforcing IL-1 circuit rather than fixed at the point of priming. Anakinra is already licensed for clinical use, has a short plasma half-life and an established safety profile in granulomatous and autoinflammatory disease^27^. This must be weighed against the requirement for IL-1 signalling in control of *M. tuberculosis* itself (if still present)^28^. The two interventions also require different therapeutic windows. Anakinra would most logically be given during the fungal phase, since it interrupts a loop engaged only after fungal recognition, whereas GSK717 targets licensing itself and could be given during or after anti-tuberculous therapy to pre-emptively prevent the primed state - potentially a prophylactic strategy balanced against NOD2-dependent mycobacterial control. Direct comparison of early NOD2 inhibition with late IL-1 blockade in a sequential in vivo model, systematically varying the timing of each relative to fungal challenge, is a necessary next step.

Several limitations merit consideration. Our coinfection model employs a severely attenuated *M. tuberculosis* strain to enable BSL-2 studies; whether fully virulent clinical strains elicit the same magnitude of NOD2-dependent priming warrants investigation. The durability of the hyperresponsive macrophage state following mycobacterial clearance in vivo remains undefined. While our analysis identifies NOD2 as the dominant regulatory node, contributions of parallel innate sensing pathways including cGAS-STING and TLR9 have not been investigated.

In summary, we propose a two-step model in which *M. tuberculosis* PAMPs engage the TLR-NF-κB and NOD2/RIP2-axis to upregulate transcription of NOD2, NLRP3, and pro-inflammatory cytokine precursors, licensing macrophages for heightened inflammasome responsiveness. Subsequent *A. fumigatus* recognition via Dectin-1 triggers ROS and NLRP3 oligomerisation, caspase-1 activation, gasdermin D cleavage, and a self-amplifying cycle of pyroptosis and cytokine release. Our findings position NOD2 as a targetable node for host-directed intervention in post-TB aspergillosis patients. The two-step model extends the classic Gram-negative NLRP3 paradigm, where LPS/TLR4 provides transcriptional priming (Signal 1) and ATP or toxins trigger assembly (Signal 2), but across two distinct pathogens separated in time. Beyond post-TB aspergillosis, inflammasome licensing therefore represents the cumulative microbial history of a tissue. For instance, a precedent exists in the gut microbiota supplies peptidoglycan that systemically primes innate immunity through NOD1 and sets the basal antimicrobial capacity of neutrophils^44^. Microbiota composition, broad-spectrum antibiotic exposure, chronic bacterial colonisation in bronchiectasis or COPD, and sequential or polymicrobial infection could set the threshold at which a subsequent, unrelated pathogen elicits damaging inflammasome output, offering a mechanistic framework for the longstanding clinical observation that coinfections and superinfections are disproportionately destructive^19^.

## Online methods

See separate document for online methods and supplement figures.

