## Supplementary Information for "*Mycobacterium tuberculosis* drives Nod2-dependent licensing of the inflammasome during *Aspergillus fumigatus* coinfection"

#### Table of Contents



***Supplementary Materials and Methods*** ... ***2***

- **WT and *Nod2* KO BMDMs culture** ... **2**
- **Differentiation of human monocyte derived macrophages (MDMs)** ... **2**
- **Cell death LDH assay** ... **2**
- **Enzyme-linked immunosorbent assay (ELISA)** ... **2**
- **DCFDA cellular reactive oxygen species (ROS) assay** ... **3**
- **Bulk RNA extraction and sequencing analysis** ... **3**
- **Preparation for Liquid chromatography – mass spectrometry (LC-MS/MS)** ... **3**
- **LC-MS/MS** ... **4**
- **Protein identification and data processing** ... **4**

***Supplementary Tables*** ... ***5***

- **Supplementary Table 1. Flow cytometry antibodies and stains** ... **5**
- **Supplementary Table 2. Cell treatment conditions** ... **6**
- **Supplementary Table 3. Western blot antibody list** ... **7**

***Supplementary Figures*** ... ***8***

- **Supplementary Figure 1. Experiment timeline and infection protocol for different cell culture models.** ... **8**
- **Supplementary Figure 2. *A. fumigatus-M. tuberculosis* coinfected BMDMs display hyperinflammatory hallmarks with enhanced ROS gene expression, enriched cytokine-related processes and pyroptotic cell death.** ... **10**
- **Supplementary Figure 3. *M. tuberculosis* infection executes full NLRP3 inflammasome- induced pyroptosis post *A. fumigatus* infection in macrophages.** ... **12**
- **Supplementary Figure 4. Identification of TLR-NOD pathway correlation in flow cytometry and bulk RNA-sequencing.** ... **14**
- **Supplementary Figure 5. Effect of *Nod2* knockout on mycobacterial modulation of host immune response to A*. fumigatus*.** ... **16**
- **Supplementary Figure 6. Increased inflammatory profile is reduced post GSK717 and anakinra pre-treatment in BMDMs, MDMs and alveolar macrophages.** ... **17**
- **Supplementary Figure 7. Fungal-dependent cell death in neutrophils and the effect of infections on individual cell population in human whole blood.** ... **19**

### Supplementary Materials and Methods

#### WT and *Nod2* KO BMDMs culture

Extracted BMDMs were centrifuged at 300 *g* for 10 min and resuspended in complete RPMI-1640 + 2 mM GlutaMAX + 25 mM HEPES + 10% FBS + 40 ng/mL m-CSF (Peprotech) + 50 µg/mL gentamicin at 37 °C, 5% $CO_2$ in T75 flask (Roche Cat. Nunc156499) for 7 days. On day 3, flasks were supplemented with additional volume of differentiation media. After completion of differentiation, BMDMs were further cultured in cRPMI + 40 ng/mL m-CSF + 10% FBS without antibiotics for 3 days before experimentation. Adherent BMDMs were detached using ice-cold PBS containing 2 mM EDTA and scrapping was applied to the flasks. BMDMs were activated with 200 U/mL murine IFN-γ (R&D systems) one day prior to experimentation. BMDMs were seeded at a concentration of 100,000 cells per well on 96 flat bottom plate, 200,000 cells per well on 24 well plate, in culture medium on the infection day.

#### Differentiation of human monocyte derived macrophages (MDMs)

The PBMC layer was collected, and negative selection of monocytes was performed with PanMonocyte Isolation Kit (Miltenyi Biotec Cat. 130-096-537). Monocytes were resuspended in differentiation media containing RPMI-1640 (Gibco Cat. 32404-014) + 2 mM GlutaMAX + 25 mM HEPES + 10% human AB serum (VWR Cat. 21001PM) (hRPMI) + 5 ng/mL gm-CSF (Gibco Cat. PHC2015) + 50 µg/mL Gentamicin. Differentiation completed on day 7, medium was replaced with hRPMI + 5 ng/mL gm-CSF + 10% human AB serum without antibiotics for 3 more days. MDMs were seeded at a concentration of 100,000 cells per well on 96 flat bottom plate in culture medium on the infection day.

#### Cell death LDH assay

At 24h post fungal infection, cell culture supernatant was transferred to a fresh 96-well flat-bottom plate and mixed with equal volume of CytoTox 96 reagent. The plate was incubated for 30 min at room temperature protected from light, and the reaction was stopped by adding stop solution. Absorbance was measured at 490 nm using a microplate reader. To determine maximum LDH release, parallel wells of uninfected cells were treated with 10× lysis solution (provided in kit) 45 min before supernatant collection. Spontaneous LDH release (background) was measured from uninfected, untreated cells incubated in parallel. Background fluorescence was subtracted from each measurement before fold increase in fluorescence intensity relative to the positive control was determined. All measurements were performed in technical triplicates, and experiments were repeated with at least three independent biological replicates.

#### Enzyme-linked immunosorbent assay (ELISA)

Cells were cultured and infected in 96-well plate for macrophages or 15 mL falcon tubes for whole blood assay. Cytokine (IL-1β, TNF-α and CXCL1) release were quantified using ELISA DuoSet kit from R&D systems from collected supernatants stored at -80 °C. Briefly, 96-well plates were coated with capture antibody overnight, blocked for 1h at RT, and incubated with standards and samples. Detection was performed with biotinylated antibodies, followed by streptavidin-HRP and substrate colorimetric quantification at 450 nm using microplate reader. Cytokine concentration was quantified from standard curves and plotted as picograms per milliliter (pg/mL).

#### DCFDA cellular reactive oxygen species (ROS) assay

The production of intracellular ROS was measured with DCFDA Cellular ROS Detection Assay Kit (Abcam, catalogue number ab113851) according to the manufacturer’s protocol. Differentiated macrophages were seeded at a concentration of 50,000 cells per well on 96 clear flat bottom plate on the day before experiment. 100 µmol/L [tert-butyl hydroperoxide (TBHP)] was used as positive control. Fluorescence at Ex/Em = 485/535 nm was recorded 3h post stimulation, using the microplate reader. Background fluorescence was subtracted from each measurement before fold increase in fluorescence intensity relative to the negative control was determined.

#### Bulk RNA extraction and sequencing analysis

Total RNA from macrophages was isolated following manufacturer’s instructions (Qiagen RNeasy Mini kit). The RNA purity and quantity were assessed using RNA-Tapestation and sent to Novogene (Cambridge, UK). Samples with an RNA integrity number (RIN) of >4.0 were qualified for RNA sequencing. QC was performed on the RNA samples using the AATI Fragment Analyzer. Once the samples passed QC, library preparation was carried out using the Novogene NGS RNA Library Prep Set with Poly-A enrichment, generating cDNA libraries with insert sizes of approximately 250–300 bp. Following internal library QC, sequencing was conducted on the NovaSeq X Plus platform using paired-end 150 bp (PE150) reads, with a data output of 6G per sample.BAM files were further processed using Qlucore Omics Explorer 3.9 (Qlucore AB, Lund, Sweden).

Differential gene expression analysis was performed in R 4.4.1 using DESeq2 package with an adjusted $p$ value threshold of $\leq 0.05$, Fc $\geq 2$. Functional enrichment analysis was performed using clusterProfiler (v4.4.4) under org.Mm.eg.db and org.Hs.eg.db packages (v3.15) for annotation. Multivariate analysis was performed using Qlucore Omics Explorer 3.9 (Qlucore AB, Lund, Sweden), with a positive threshold of 0.1 for log2 transformation for genes detected in over 70% of samples. Normalised data were used to evaluate differential gene expression between groups. To identify unique and shared differentially regulated genes, Venn diagram, heatmap, volcano plot and bar plots were used.

#### Preparation for Liquid chromatography – mass spectrometry (LC-MS/MS)

10 µL of lysate aliquot was thawed on ice. 7 µL 25 mM ammonium bicarbonate buffer was added to lysate in 3x LoBind microtube. The microtube was vortexed and spun down. 5 µL (0.5 volumes) of TCEP and 5 µL (0.5 volumes) of CAA were added to each lysate. Tubes were shaken for 10 min at room temperature. 80 uL acetonitrile was added to each sample (4 volumes for 1 volume of sample). Microtubes were gently vortexed on a low setting to mix for 5 seconds followed by centrifugation for 5 min at 16,000 g (or max speed). 95% supernatant was removed by pipetting slowly and wash with 1 mL 80% ethanol. Centrifuged for 2 min at 16,000 g. Removed 95% of wash. Repeated wash steps for a total of 3 washes. Removed 100% of final wash. 25 µL of digestion buffer (14 ng/µL trypsin in 25 mM ammonium bicarbonate) was added to the protein pellet of each sample. Tubes were spun down then incubate in a thermomixer at 600 rpm overnight at 37 °C. On the next day, sample volume was adjusted with 0.1% formic acid so peptides were at a concentration of 200 ng/20 µL. Aliquoted 40 µL of each sample and stored at -20 °C or -80 °C before submission to the facility.

## LC-MS/MS

The samples were diluted in the 0.1% FA to a concentration of 10 ng/µL and submitted to Imperial College 4D-Proteomics Facility by Jianan Lu (Department of Chemistry). All samples were analysed by using an Evosep One (Evosep) coupled with a timsTOF HT (Bruker) equipped with a PepSep15cm x 150 µm, 1.5 µm analytical column (Bruker). 50 µL of each sample peptides were loaded onto Evotips according to manufacturer’s instruction and separated by the Evosep 30SPD workflow (analytical solvents A: 0.1% FA and B: acetonitrile plus 0.1% FA). Column was held at 40 °C. Data were acquired in data-independent acquisition PASEF mode with the following settings: m/z range from 100 m/z to 1700 m/z, ion mobility range from 1/K0 =1.30 to 0.85 $Vs/cm^2$ using equal ion accumulation and ramp times in the dual TIMS analyser of 100 ms each. Each cycle consisted of 8 PASEF ramps covering 21 mass steps each with 25 Da windows each with 2/3 non-overlapping ion mobility windows covering the 475 to 1000 m/z range and 0.85 and 1.26 $Vs/cm^2$ ion mobility range. The collision energy was lowered as a function of increasing ion mobility from 59 eV at 1/K0 = 1.6 $Vs/cm^2$ to 20 eV at 1/K0 = 0.6 $Vs/cm^2$.

#### Protein identification and data processing

LC-MS/MS data were processed using real-time processing platform ProteoScape (Bruker) with the workflow of “dia-PASEF-RT Spectronaut19” and the following parameters: Human database (downloaded from UniProt 30 July 2024); Trypsin/P with two missed cleavages; C carbamidomethylation, Oxidation and N-terminal Acetylation were enabled with maximum of five variable modifications. Protein Q-value (FDR) cut-off at 0.01 to be considered as identified. All the other parameters were set to default. List of proteins was imported to Qlucore for data visualization (p value (q) $< 0.05$, Fold change $\geq 2$, threshold $> 0.01$) using Venn diagram, volcano plot and heatmaps. Functional protein association networks for the identified differentially expressed proteins were generated via the STRING database (string-db.org). Clusters were created using MCL clustering methods.

### Supplementary Tables

#### Supplementary Table 1. Flow cytometry antibodies and stains

| Host Species | Antibody | Fluorochrome | Clone | Manufacturer and catalogue number | Dilution |
| --- | --- | --- | --- | --- | --- |
| Human | Live/Dead | NA | NA | Invitrogen/L23105 | 1:1000 |
| | HLA-DR | BUV563 | L203.rMAb | BD/752494 | 1:100 |
| | CD14 | AF594 | HCD14 | BioLegend/325630 | 1:2500 |
| | CD16 | V450 | 3G8 | BD/560474 | 1:1000 |
| | CD94 | BUV395 | HP-3D9 | BD/743954 | 1:1000 |
| | CD127 | BUV496 | HIL-7R-M21 | BD/749984 | 1:1000 |
| | CD11c | PE-Cy5 | 3.9 | BioLegend/301610 | 1:1000 |
| | CD56 | Spark NIR 685 | 5.1H11 | BioLegend/362564 | 1:500 |
| | CD123 | BUV661 | 9F5 | BD/741628 | 1:1000 |
| | CD15 | PE | VIMC6 | MACS/130113485 | 1:1000 |
| | CD11b | AF700 | ICRF44 | Biolegend/ 301355 | 1:1000 |
| | CD45 | RB545 | HI30 | BD Biosciences/569767 | 1:1000 |
| | CD206 | PE | C068C2 | Biolegend/141705 | 1:1000 |
| | CD19 | BUV805 | HIB19 | BD/742007 | 1:1000 |
| | CD3 | RB545 | OKT3 | BD/756550 | 1:500 |
| | IFN-γ | BV785 | 4S.B3 | BioLegend/502542 | 1:400 |
| | IL-1β | AF647 | JK1B-1 | BioLegend/508208 | 1:250 |
| | TNF-α | PE-DAZZLE 594 | Mab11 | BioLegend/502946 | 1:250 |
| | Caspase-1 | Cy7 | Polyclonal | Bioss Antibodies / bs-10743R-Cy7-TR | 1:5000 |
| | Dectin-1 | AF700 | 259931 | R&D/FAB1859N | 1:1000 |
| | NOD2 | DyLight405 | Monoclonal | Novus Biologicals, NB100-524V | 1:2500 |
| | *M. tuberculosis* | eGFP | N/A | N/A | N/A |
| | *A. fumigatus* | DsRED | N/A | N/A | N/A |
| Murine | TLR-2 | PE-Cy7 | QA16A01 | Biolegend/153011 | 1:1000 |
| | Dectin-1 | APC | RH1 | Biolegend/144306 | 1:1000 |
| | NOD2 | AF488 | 2D9 | Novus Biologicals, NB 100-524 AF488 | 1:1000 |
| | CD206 | Af700 | C068C2 | Biolegend/141734 | 1:1000 |

### Supplementary Table 2. Cell treatment conditions

| Treatment | Concentration | Manufacturer and catalogue number |
| --- | --- | --- |
| LPS | 100 ng/mL | Sigma-Aldrich Cat. L2630 |
| Nigericin | 20 µM | Sigma-Aldrich Cat. N7143 |
| GSK717 (NOD2 inhibitor) | 5 µM | Merck Milliepore Cat. 5.33718 |
| MDP (Muramyl dipeptide, NOD2 agonist) | 1 µg/mL | BioVision, Cat. B2532-1 |
| Anakinra (IL-1 receptor antagonist) | 10 µg/mL | Sobi, anakinra/Kineret |

### Supplementary Table 3. Western blot antibody list

| Antibody type | Target | Reactivity | Dilution | Catalog no. |
| --- | --- | --- | --- | --- |
| Primary | NOD2 | anti-mouse/human | 1:1000 | PA5-104317 |
| Primary | Total GSDMD | anti-mouse | 1:1000 | E9S1X, 39754 |
| Primary | Cleaved GSDMD | anti-mouse | 1:1000 | Asp276, E3E3P 10137 |
| Primary | NLRP3 | anti-mouse/human | 1:1000 | AG-20B-0014 |
| Primary | Caspase 1/p20 | anti-mouse | 1:1000 | AG-20B-0042 |
| Primary | Caspase 1/p20 | anti-human | 1:2000 | 22915-1-AP |
| Primary | GAPDH | anti-mouse | 1:2000 | D16H11,5174 |
| Primary | α-tubulin | anti-mouse/human | 1:1000 | Cell Signalling, 2128T |
| Primary | IL-1β | anti-mouse/human | 1:1000 | NB600-633 |
| Primary | DC-SIGN | anti-human | 1:1000 | Cell Signaling,13193T |
| Primary | Dectin-2 | anti-mouse/human | 1:1000 | Abcam, ab107572 |
| Secondary | Goat anti-mouse | N/A | 1:10,000 | Abcam, ab205719 |
| Secondary | Goat anti-rabbit | N/A | 1:10,000 | Abcam, ab205718 |

### Supplementary Figures

**Supplementary Figure 1. Experiment timeline and infection protocol for different cell culture models.**

BAL-isolated AMs (A), PBMC-derived MDMs (B), BMDMs (C) and whole blood (D).

(A) Alveolar macrophage infection model: Isolation of primary alveolar cells from lung BAL fluid on Day 0, followed by culture in antibiotic-free medium (Days 1–3). Cells are infected overnight on Day 4 with *Mycobacterium tuberculosis* (MOI 0.5), pre-treated for 2 hours on Day 5 with NOD2 inhibitor (GSK717) or IL-1R antagonist (Anakinra), and subsequent secondary challenge with *Aspergillus fumigatus* (A. fumigatus.) conidia (MOI 2, 6–24 hours). (B) PBMC-derived MDM model: Timeline of peripheral blood mononuclear cell (PBMC) isolation and monocyte-derived macrophage (MDM) differentiation over 7 days, followed by *M. tuberculosis* infection, inhibitor pre-treatment, and secondary *A. fumigatus* conidia challenge. (C) Bone marrow-derived macrophage model: Timeline of monocyte isolation from bone marrow (Days 0–7), stabilization in antibiotic-free conditions, overnight infection with *M. tuberculosis* (MOI 0.5), drug pre-treatment (GSK717 or Anakinra), and secondary challenge with *A. fumigatus* conidia. (D) Whole blood assay protocol: 1:1 RPMI1640 - whole blood dilution with simultaneous drug pre-treatment to co-incubation with *M. tuberculosis* (MOI 0.1) and *A. fumigatus* (MOI 0.5), a maximum incubation of 6 h for sample collection for downstream microbiological and immunological assays.

**A**

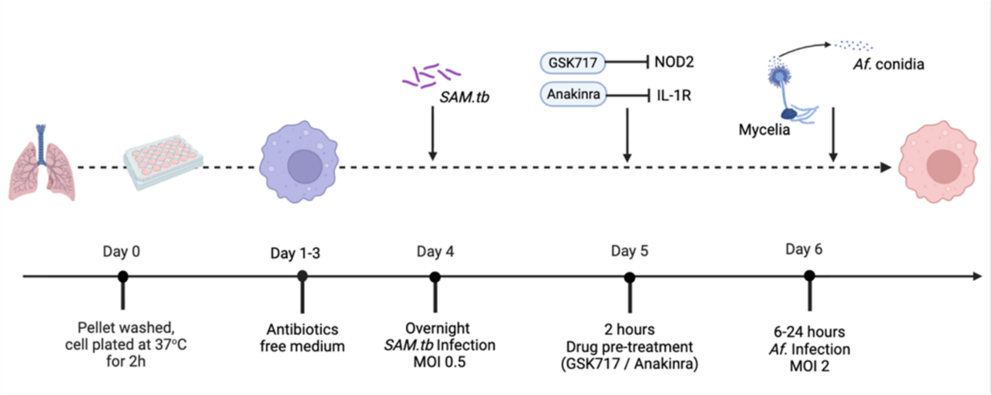


*SAM.tb*
GSK717
NOD2
Anakinra
IL-1R
Mycelia
*Af.* conidia
Day 0
Pellet washed, cell plated at 37°C for 2h
Day 1-3
Antibiotics free medium
Day 4
Overnight *SAM.tb* Infection MOI 0.5
Day 5
2 hours Drug pre-treatment (GSK717 / Anakinra)
Day 6
6-24 hours *Af.* Infection MOI 2


**B**

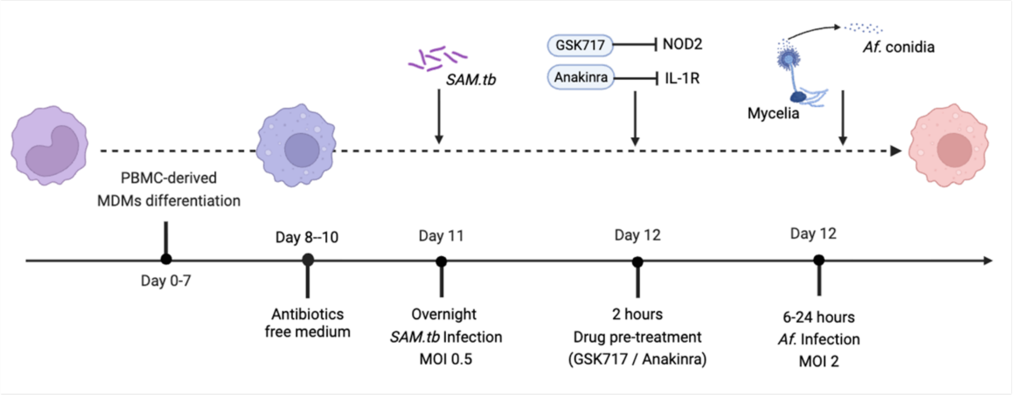


*SAM.tb*
GSK717
NOD2
Anakinra
IL-1R
Mycelia
*Af.* conidia
PBMC-derived MDMs differentiation
Day 0-7
Day 8--10
Antibiotics free medium
Day 11
Overnight *SAM.tb* Infection MOI 0.5
Day 12
2 hours Drug pre-treatment (GSK717 / Anakinra)
Day 12
6-24 hours *Af.* Infection MOI 2


**C**

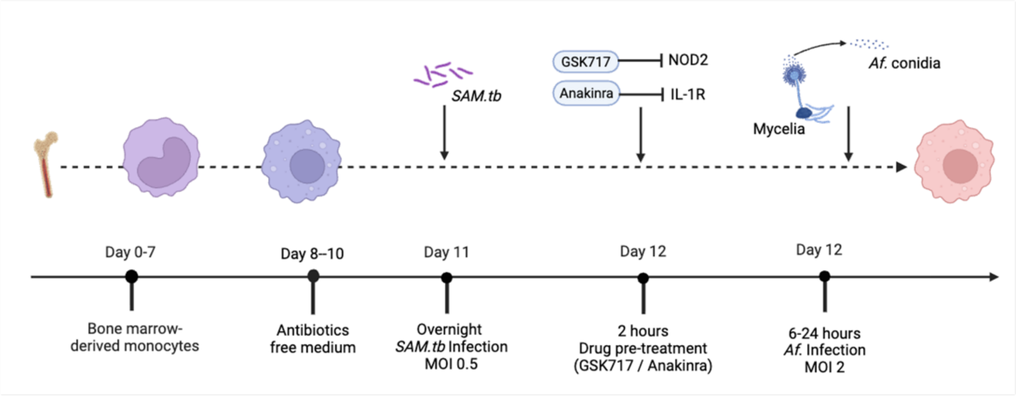


*SAM.tb*
GSK717
NOD2
Anakinra
IL-1R
Mycelia
*Af.* conidia
Day 0-7
Bone marrow-derived monocytes
Day 8--10
Antibiotics free medium
Day 11
Overnight *SAM.tb* Infection MOI 0.5
Day 12
2 hours Drug pre-treatment (GSK717 / Anakinra)
Day 12
6-24 hours *Af.* Infection MOI 2


**D**

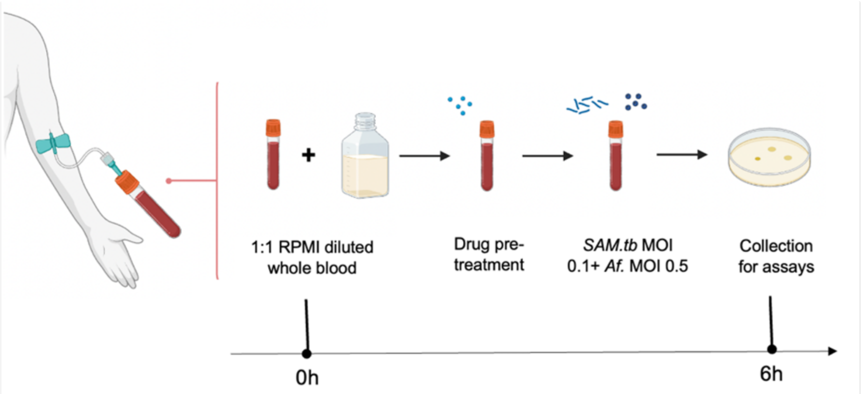


1:1 RPMI diluted whole blood
Drug pre-treatment
*SAM.tb* MOI 0.1+ *Af.* MOI 0.5
Collection for assays
0h
6h

**Supplementary Figure 2. *A. fumigatus-M. tuberculosis*-coinfected BMDMs display hyperinflammatory hallmarks with enhanced ROS gene expression, enriched cytokine-related processes and pyroptotic cell death.**

Heatmap of ROS-related (A) and interferon-gamma related (B) differentially expressed genes (DEGs) in wildtype infected BMDMs. (C) Network plot of 128 DEGs from “NOD-like receptor signalling pathway” cluster of all 5893 DEGs derived from wildtype BMDMs Kruskal Wallis test. 128 DEGs are further classified into subclusters shown in different colours. (D) Sankey plot for 7 enriched Biological Processes of 128 DEGs from GO analysis of “NOD-like receptor signalling pathway” cluster. Sankey diagram visualized GO terms and the genes annotated within, where only the most significant related terms are presented. (E) Significantly enriched KEGG pathways and GO terms for 128 DEGs from “NOD-like receptor signalling pathway” cluster of all 5893 DEGs. Kruskal Wallis test $p < 0.05$, 3 biological replicates with technical triplicates performed for all groups (untreated, *A. fumigatus, M. tuberculosis, A. fumigatus-M. tuberculosis*) in wildtype BMDMs.

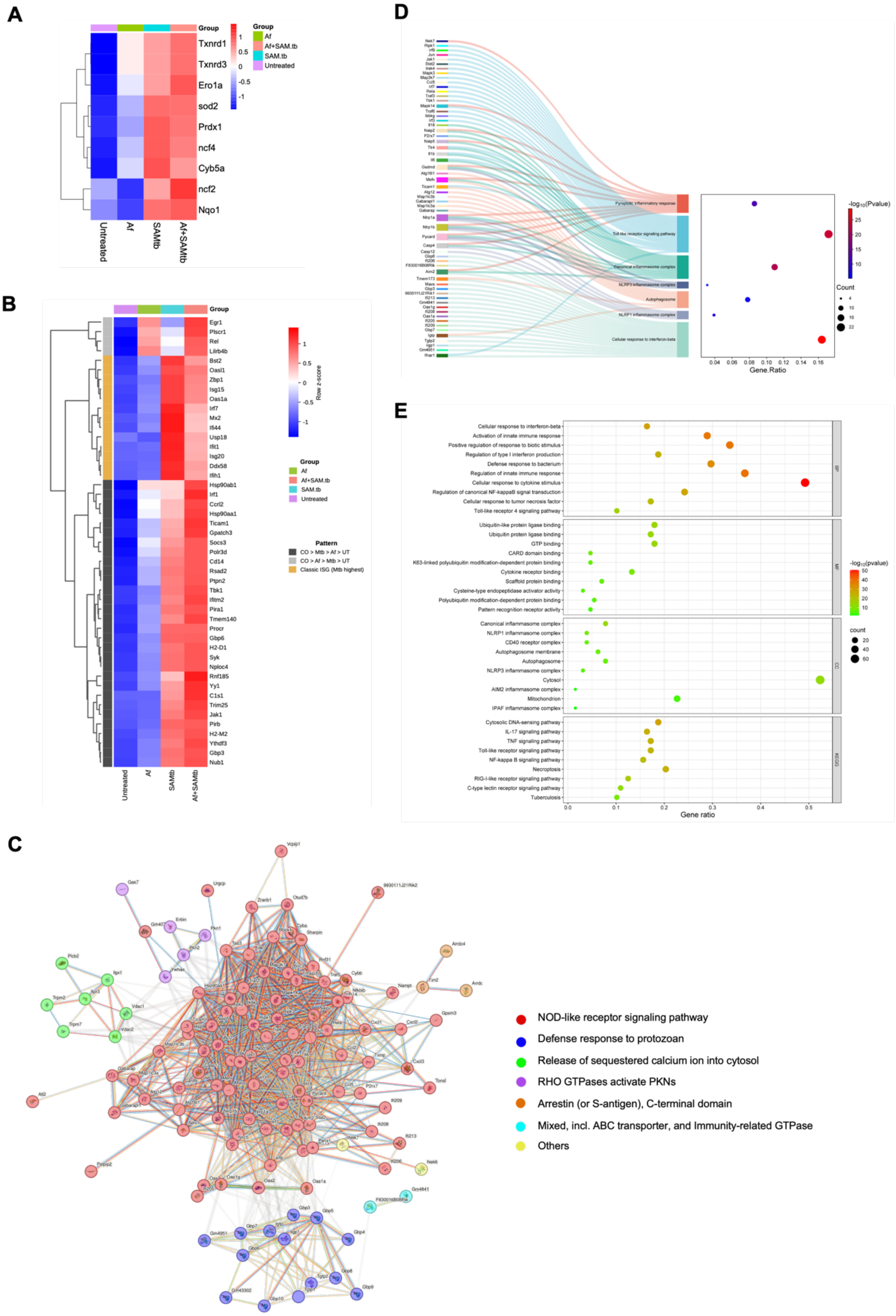


A
Group
Txnrd1
Txnrd3
Ero1a
sod2
Prdx1
ncf4
Cyb5a
ncf2
Nqo1
Untreated
Af
SAMtb
Af+SAMtb
1
0.5
0
-0.5
-1
Group
Af
Af+SAM.tb
SAM.tb
Untreated

B
Group
Egr1
Plscr1
Rel
Lilrb4b
Bst2
Oasl1
Zbp1
Isg15
Oas1a
Irf7
Mx2
Ifi44
Usp18
Ifit1
Isg20
Ddx58
Ifih1
Hsp90ab1
Irf1
Ccrl2
Hsp90aa1
Ticam1
Gpatch3
Socs3
Polr3d
Cd14
Rsad2
Ptpn2
Tbk1
Ifitm2
Pira1
Tmem140
Procr
Gbp6
H2-D1
Syk
Nploc4
Rnf185
Yy1
C1s1
Trim25
Jak1
Pirb
H2-M2
Ythdf3
Gbp3
Nub1
Untreated
Af
SAMtb
Af+SAMtb
1
0.5
0
-0.5
-1
Row z-score
Group
Af
Af+SAM.tb
SAM.tb
Untreated
Pattern
CO > Mtb > Af > UT
CO > Af > Mtb > UT
Classic ISG (Mtb highest)

C
Vcpip1
Gas7
Urgcp
9930111J21Rik2
Zranb1
Otud7b
Erbin
Pkn1
Pkn2
Ywhae
Rbck1
Cyba
Sharpin
Tab3
Xiap
Rnf31
Map3k7
Birc3
Tnfaip3
Traf5
Cybb
Arrdc4
Txn2
Arrdc
Plcb2
Itpr1
Itpr3
Trpm2
Trpm7
Vdac1
Vdac2
Hsp90aa1
Traf2
Mapk14
Nfkbib
Trim14
Nampt
Ripk2
Ikbkg
Naip5
Naip2
Ripk3
Ripk1
Ticam1
Traf6
Traf3
Jun
Rela
Cxcl1
Cxcl2
Gpsm3
Bcl2
Map1lc3b
Nod1
Jak1
Tlr4
Il6
Ccl2
Txnip
Cxcl3
Gabarap
Map1lc3a
Casp12
Card9
Mefv
Mavs
Irf3
Il18
Ccl5
P2rx7
Tonsl
Atl2
Atg12
Gabarapl1
Atg16l1
Pycard
Ifi209
Nlrp1b
Nlrp1a
Nlrx1
Irf7
Aim2
Stat2
Ifi208
Ifnar1
Nlrc5
Panx1
Nek7
Ifi213
Pstpip2
Irf9
Ifi206
Nek6
Oas1g
Ifi205
Oas2
Oas1a
Gm4841
F830016B08Rik
Gbp3
Gbp5
Gbp7
Igtp
Iigp1
Gbp4
Gm4951
Gbp6
Gbp8
Tgtp2
Tgtp1
Gbp9
Gm43302
Gbp10
NOD-like receptor signaling pathway
Defense response to protozoan
Release of sequestered calcium ion into cytosol
RHO GTPases activate PKNs
Arrestin (or S-antigen), C-terminal domain
Mixed, incl. ABC transporter, and Immunity-related GTPase
Others

D
Nek7
Ripk1
Irf9
Jun
Jak1
Stat2
Irak4
Mapk3
Map3k7
Ccl5
Irf7
Rela
Traf3
Tbk1
Mapk14
Traf6
Ikbkg
Irf3
Il18
Naip2
P2rx7
Naip5
Tlr4
Il1b
Il6
Gsdmd
Atg16l1
Mefv
Ticam1
Atg12
Map1lc3b
Gabarapl1
Map1lc3a
Gabarap
Nlrp1a
Nlrp1b
Pycard
Casp4
Casp12
Gbp6
Ifi206
F830016B08Rik
Aim2
Tmem173
Mavs
Gbp3
9930111J21Rik1
Ifi213
Gm4841
Oas1g
Ifi208
Oas1a
Ifi205
Ifi209
Gbp7
Igtp
Tgtp2
Iigp1
Gm4951
Ifnar1
Pyroptotic inflammatory response
Toll-like receptor signaling pathway
Canonical inflammasome complex
NLRP3 inflammasome complex
Autophagosome
NLRP1 inflammasome complex
Cellular response to interferon-beta
0.04 0.06 0.08 0.10 0.12 0.14 0.16
Gene.Ratio
$-log_{10}$(Pvalue)
25
20
15
10
Count
4
10
16
22

E
Cellular response to interferon-beta
Activation of innate immune response
Positive regulation of response to biotic stimulus
Regulation of type I interferon production
Defense response to bacterium
Regulation of innate immune response
Cellular response to cytokine stimulus
Regulation of canonical NF-kappaB signal transduction
Cellular response to tumor necrosis factor
Toll-like receptor 4 signaling pathway
BP
Ubiquitin-like protein ligase binding
Ubiquitin protein ligase binding
GTP binding
CARD domain binding
K63-linked polyubiquitin modification-dependent protein binding
Cytokine receptor binding
Scaffold protein binding
Cysteine-type endopeptidase activator activity
Polyubiquitin modification-dependent protein binding
Pattern recognition receptor activity
MF
Canonical inflammasome complex
NLRP1 inflammasome complex
CD40 receptor complex
Autophagosome membrane
Autophagosome
NLRP3 inflammasome complex
Cytosol
AIM2 inflammasome complex
Mitochondrion
IPAF inflammasome complex
CC
Cytosolic DNA-sensing pathway
IL-17 signaling pathway
TNF signaling pathway
Toll-like receptor signaling pathway
NF-kappa B signaling pathway
Necroptosis
RIG-I-like receptor signaling pathway
C-type lectin receptor signaling pathway
Tuberculosis
KEGG
0.0 0.1 0.2 0.3 0.4 0.5
Gene ratio
$-log_{10}$(pvalue)
50
40
30
20
10
count
20
40
60

**Supplementary Figure 3. *M. tuberculosis* infection executes full NLRP3 inflammasome- induced pyroptosis post *A. fumigatus* infection in macrophages.** (A) Fold change of protein expression for NLRP3 inflammasome pathway components. Immunoblot quantification from 3-7 BMDMs biological replicates, NLRP3 n=7, ASC n=4, total GSDMD n=7, GSDMDN n=3, Pro-casp1 n=7, caspase-1 n=3, pro- IL-1β n=4, NOD2 n=7. (B) Representative western blotting and quantification against Dectin-2 and DC-SIGN in 3 BMDMs biological replicates. (C) 14 DEGs from the canonical inflammasome cluster of all 5893 DEGs identified by Kruskal Wallis comparison of the wildtype group, are shown in a network plot. Data are expressed as mean value ± SEM (*$p < 0.05$, **$p < 0.01$, ***$p < 0.001$, Kruskal Wallis test).

**A**

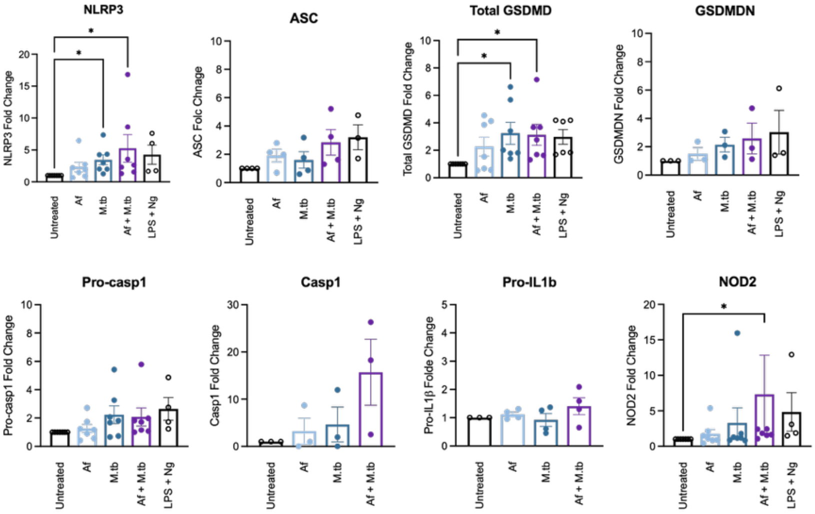

NLRP3
NLRP3 Fold Change
0 5 10 15 20
* *
Untreated
Af
M.tb
Af + M.tb
LPS + Ng

ASC
ASC Folc Chnage
0 2 4 6 8 10
Untreated
Af
M.tb
Af + M.tb
LPS + Ng

Total GSDMD
Total GSDMD Fold Change
0 2 4 6 8 10
* *
Untreated
Af
M.tb
Af + M.tb
LPS + Ng

GSDMDN
GSDMDN Fold Change
0 2 4 6 8 10
Untreated
Af
M.tb
Af + M.tb
LPS + Ng

Pro-casp1
Pro-casp1 Fold Change
0 2 4 6 8 10
Untreated
Af
M.tb
Af + M.tb
LPS + Ng

Casp1
Casp1 Fold Change
0 10 20 30
Untreated
Af
M.tb
Af + M.tb

Pro-IL1b
Pro-IL1β Folde Change
0 1 2 3 4 5
Untreated
Af
M.tb
Af + M.tb

NOD2
NOD2 Fold Change
0 5 10 15 20
*
Untreated
Af
M.tb
Af + M.tb
LPS + Ng


**B**

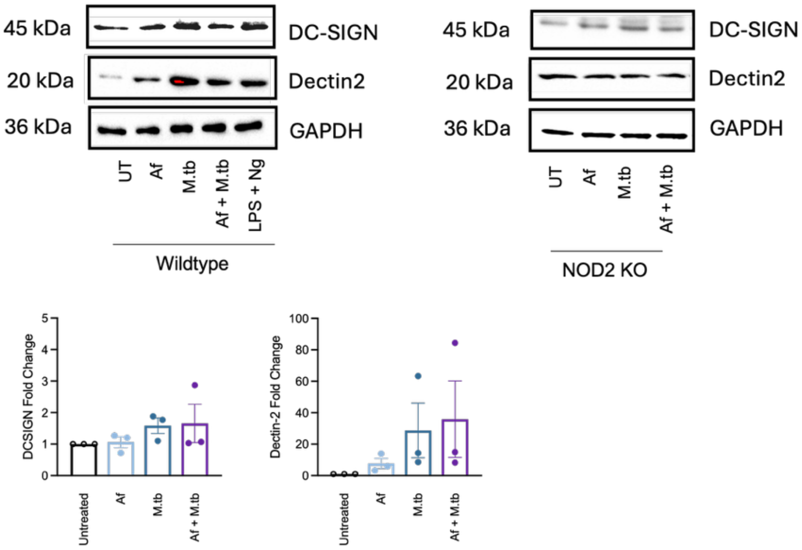

45 kDa
DC-SIGN
20 kDa
Dectin2
36 kDa
GAPDH
UT
Af
M.tb
Af + M.tb
LPS + Ng
Wildtype

45 kDa
DC-SIGN
20 kDa
Dectin2
36 kDa
GAPDH
UT
Af
M.tb
Af + M.tb
NOD2 KO

DCSIGN Fold Change
0 1 2 3 4 5
Untreated
Af
M.tb
Af + M.tb

Dectin-2 Fold Change
0 20 40 60 80 100
Untreated
Af
M.tb
Af + M.tb


**C**

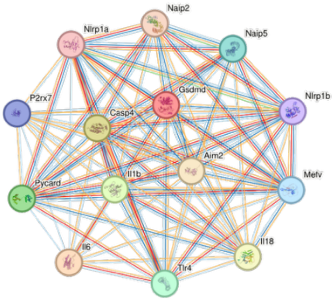

Naip2
Nlrp1a
Naip5
P2rx7
Gsdmd
Nlrp1b
Casp4
Aim2
Il1b
Mefv
Pycard
Il6
Il18
Tlr4

**Supplementary Figure 4. Identification of TLR-NOD pathway correlation in flow cytometry and bulk RNA-sequencing.**

Representative flow cytometry dot plots illustrating the gating strategy to identify differentiated macrophages from mice bone marrows (A) and $CD45^{+}$ $CD11c^{+}$ $HLADR^{+}$ $CD11b^{-}$ $CD206^{+}$ alveolar macrophages from human BAL fluid (B). (C) Dot plots and percentage positive quantification for NOD2 and TLR2 expression under *A. fumigatus* and MDP stimulation. (D) Correlation matrix for NOD and TLR pathway mRNA gene expression. (E) NLR and TLR pathway score for each condition in wildtype BMDMs. Data are expressed as mean value ± SEM (*$p < 0.05$, **$p < 0.01$, ***$p < 0.001$, Kruskal Wallis test).

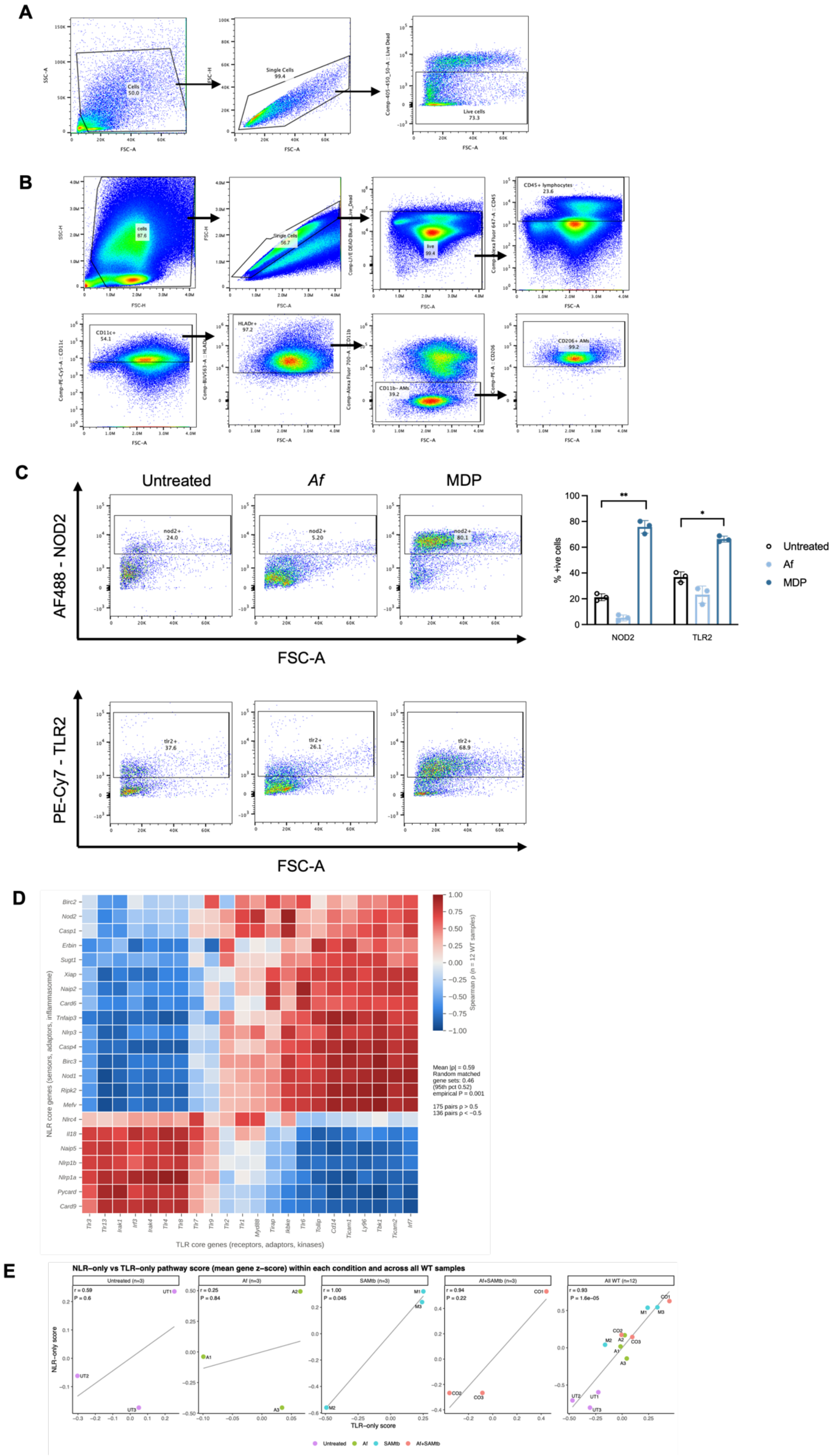

A
SSC-A
150K 100K 50K 0
Cells 50.0
0 20K 40K 60K
FSC-A
FSC-H
100K 80K 60K 40K 20K 0
Single Cells 99.4
0 20K 40K 60K
FSC-A
Comp-405-450_50-A :: Live Dead
$10^5$ $10^4$ $10^3$ 0 $-10^3$
Live cells 73.3
0 20K 40K 60K
FSC-A
B
SSC-H
4.0M 3.0M 2.0M 1.0M 0
cells 87.6
0 1.0M 2.0M 3.0M 4.0M
FSC-H
FSC-H
4.0M 3.0M 2.0M 1.0M 0
Single Cells 56.7
0 1.0M 2.0M 3.0M 4.0M
FSC-A
Comp-LIVE DEAD Blue-A :: Live_Dead
$10^6$ $10^5$ $10^4$ 0
live 99.4
0 1.0M 2.0M 3.0M 4.0M
FSC-A
Comp-Alexa Fluor 647-A :: CD45
$10^5$ $10^4$ $10^3$ $10^2$ $10^1$ $10^0$
CD45+ lymphocytes 23.6
0 1.0M 2.0M 3.0M 4.0M
FSC-A
Comp-PE-Cy5-A :: CD11c
$10^6$ $10^5$ $10^4$ $10^3$ $10^2$ $10^1$ $10^0$
CD11c+ 54.1
0 1.0M 2.0M 3.0M 4.0M
FSC-A
Comp-BUV563-A :: HLADr
$10^6$ $10^5$ $10^4$ 0
HLADr+ 97.2
0 1.0M 2.0M 3.0M 4.0M
FSC-A
Comp-Alexa Fluor 700-A :: CD11b
$10^6$ $10^5$ $10^4$ 0
CD11b- AMs 39.2
0 1.0M 2.0M 3.0M 4.0M
FSC-A
Comp-PE-A :: CD206
$10^6$ $10^5$ $10^4$ 0
CD206+ AMs 99.2
0 1.0M 2.0M 3.0M 4.0M
FSC-A
C
Untreated
*Af*
MDP
AF488 - NOD2
$10^5$ $10^4$ $10^3$ 0 $-10^3$
nod2+ 24.0
0 20K 40K 60K
$10^5$ $10^4$ $10^3$ 0 $-10^3$
nod2+ 5.20
0 20K 40K 60K
$10^5$ $10^4$ $10^3$ 0 $-10^3$
nod2+ 80.1
0 20K 40K 60K
FSC-A
% +ive cells
100 80 60 40 20 0
**
*
NOD2
TLR2
Untreated
Af
MDP
PE-Cy7 - TLR2
$10^5$ $10^4$ $10^3$ 0 $-10^3$
tlr2+ 37.6
0 20K 40K 60K
$10^5$ $10^4$ $10^3$ 0 $-10^3$
tlr2+ 26.1
0 20K 40K 60K
$10^5$ $10^4$ $10^3$ 0 $-10^3$
tlr2+ 68.9
0 20K 40K 60K
FSC-A
D
NLR core genes (sensors, adaptors, inflammasome)
*Birc2*
*Nod2*
*Casp1*
*Erbin*
*Sugt1*
*Xiap*
*Naip2*
*Card6*
*Tnfaip3*
*Nlrp3*
*Casp4*
*Birc3*
*Nod1*
*Ripk2*
*Mefv*
*Nlrc4*
*Il18*
*Naip5*
*Nlrp1b*
*Nlrp1a*
*Pycard*
*Card9*
*Tlr3*
*Tlr13*
*Irak1*
*Irf3*
*Irak4*
*Tlr4*
*Tlr8*
*Tlr7*
*Tlr9*
*Tlr2*
*Tlr1*
*Myd88*
*Tirap*
*Ikbke*
*Tlr6*
*Tollip*
*Cd14*
*Ticam1*
*Ly96*
*Tbk1*
*Ticam2*
*Irf7*
TLR core genes (receptors, adaptors, kinases)
1.00 0.75 0.50 0.25 0.00 −0.25 −0.50 −0.75 −1.00
Spearman ρ (n = 12 WT samples)
Mean |ρ| = 0.59
Random matched gene sets: 0.46
(95th pct 0.52)
empirical P = 0.001
175 pairs ρ > 0.5
136 pairs ρ < −0.5
E
NLR–only vs TLR–only pathway score (mean gene z–score) within each condition and across all WT samples
NLR–only score
Untreated (n=3)
r = 0.59
P = 0.6
UT1
UT2
UT3
0.2 0.1 0.0 −0.1
−0.3 −0.2 −0.1 0.0 0.1 0.2
Af (n=3)
r = 0.25
P = 0.84
A2
A1
A3
0.50 0.25 0.00 −0.25 −0.50
−0.10 −0.05 0.00 0.05
SAMtb (n=3)
r = 1.00
P = 0.045
M1
M3
M2
0.2 0.0 −0.2 −0.4 −0.6
−0.50 −0.25 0.00 0.25
Af+SAMtb (n=3)
r = 0.94
P = 0.22
CO1
CO2
CO3
0.4 0.2 0.0 −0.2 −0.4
−0.2 0.0 0.2 0.4
All WT (n=12)
r = 0.93
P = 1.6e−05
CO1
M1
M3
CO2
M2
A2
CO3
A1
A3
UT2
UT1
UT3
0.5 0.0 −0.5
−0.50 −0.25 0.00 0.25
TLR–only score
Untreated
Af
SAMtb
Af+SAMtb

**Supplementary Figure 5. Effect of *Nod2* knockout on mycobacterial modulation of host immune response to A*. fumigatus*.**

(A) Heatmap of 118 differentially expressed proteins (DEPs) between wildtype coinfected and *Nod2* knockout coinfected BMDMs, all groups are shown. Welch t test comparison of wildtype coinfection vs *Nod2* knockout BMDMs on $p < 0.05$, Fold change $\geq 2$. (B) Volcano plot showing the macrophage DEPs between *Nod2* knockout A. fumigatus vs *Nod2* knockout untreated on $p < 0.05$, Fold change $\geq 2$, welch t test comparison. (C) GO analysis performed on 82 DEPs between *Nod2* knockout A. fumigatus vs *Nod2* knockout untreated. The top ranked KEGG pathways and enriched terms for BP, MF, CC are shown.

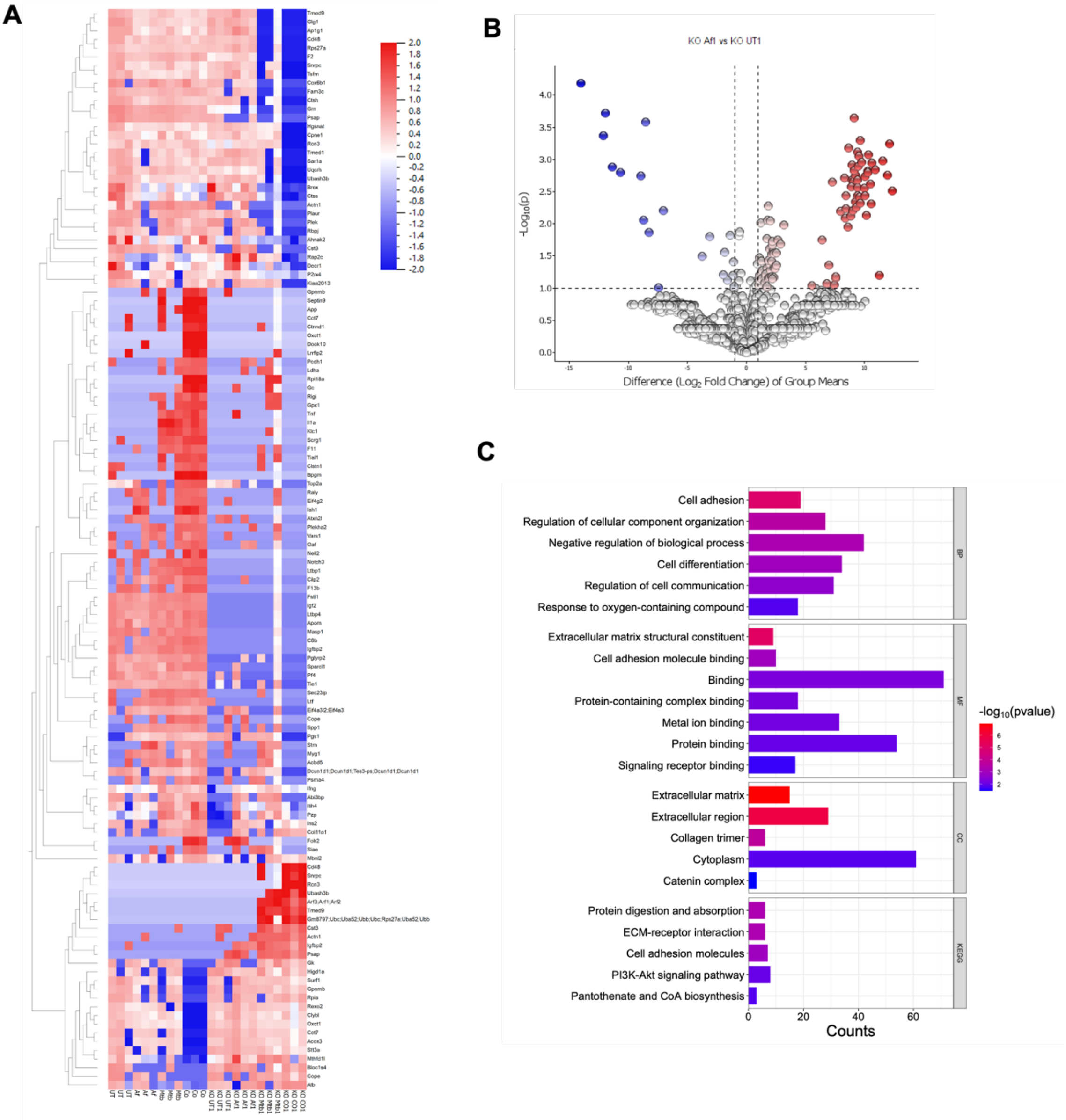

**Supplementary Figure 6. Increased inflammatory profile is reduced post GSK717 and anakinra pre-treatment in BMDMs, MDMs and alveolar macrophages.**

(A) Representative dot plot and bar plot for the effect of GSK717 on *DsRed-A. fumigatus* uptake quantification in BMDMs 0.5 h post fungal infection during single *A. fumigatus* And mycobacterial-fungal coinfection. BMDMs are infected with live *M. tuberculosis* MOI0.5 overnight followed by *DsRed-A. fumigatus* MOI2 for 0.5 h on the next day. Live infection of MDMs with *M. tuberculosis* MOI0.5 overnight. On the following day, perform CEA10 *A. fumigatus* MOI 2 infection post 2h of GSK717 treatment. MDMs cytotoxicity percentage is measured at 24h post fungal challenge using LDH assay with OD measured at 490nm (B); level of IL-1β quantified using ELISA (C); the effect of mycobacteria on fungal survival 3 h post infection assessed with CFU quantification (D). (E) Representative dot plots for *DsRed-A. fumigatus* and *eGFP-M. tuberculosis* positive percentage in alveolar macrophages 6 h post fungal infection. Alveolar macrophages are infected with live *M. tuberculosis* MOI0.5 overnight. Anakinra (10 µg/mL) is pretreated 2h prior to *DsRed-A. fumigatus* MOI2 infection for 6 h on the next day. (F) Representative western blotting against NLRP3 inflammasome pathway components in untreated and anakinra treated alveolar macrophages. Data are expressed as mean value ± SEM (ns = not significant, *$p < 0.05$, **$p < 0.01$, ***$p < 0.001$, one way ANOVA analysis, biological replicates with technical triplicates).

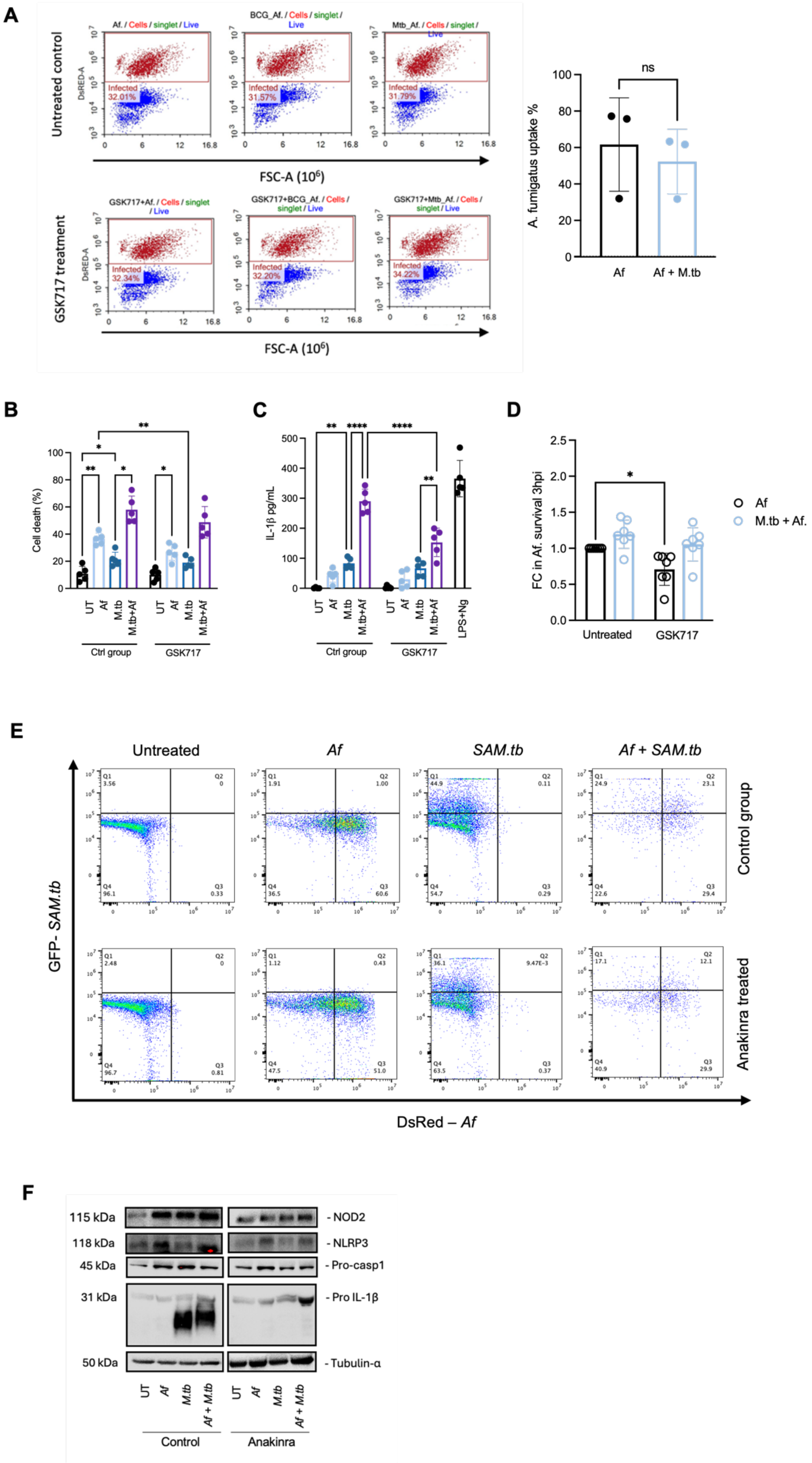

A
Untreated control
Af. / Cells / singlet / Live
BCG_Af. / Cells / singlet / Live
Mtb_Af. / Cells / singlet / Live
DsRED-A
Infected 32.01%
Infected 31.57%
Infected 31.79%
FSC-A ($10^6$)
GSK717 treatment
GSK717+Af. / Cells / singlet / Live
GSK717+BCG_Af. / Cells / singlet / Live
GSK717+Mtb_Af. / Cells / singlet / Live
DsRED-A
Infected 32.34%
Infected 32.20%
Infected 34.22%
FSC-A ($10^6$)
A. fumigatus uptake %
100 80 60 40 20 0
ns
Af
Af + M.tb
B
Cell death (%)
100 80 60 40 20 0
UT Af M.tb M.tb+Af
Ctrl group
UT Af M.tb M.tb+Af
GSK717
C
IL-1β pg/mL
500 400 300 200 100 0
UT Af M.tb M.tb+Af
Ctrl group
UT Af M.tb M.tb+Af
GSK717
LPS+Ng
D
FC in Af. survival 3hpi
2.5 2.0 1.5 1.0 0.5 0.0
Untreated
GSK717
Af
M.tb + Af.
E
GFP- SAM.tb
Untreated
Af
SAM.tb
Af + SAM.tb
Control group
Q1 3.56 Q2 0 Q4 96.1 Q3 0.33
Q1 1.91 Q2 1.00 Q4 36.5 Q3 60.6
Q1 44.9 Q2 0.11 Q4 54.7 Q3 0.29
Q1 24.9 Q2 23.1 Q4 22.6 Q3 29.4
Anakinra treated
Q1 2.48 Q2 0 Q4 96.7 Q3 0.81
Q1 1.12 Q2 0.43 Q4 47.5 Q3 51.0
Q1 36.1 Q2 9.47E-3 Q4 63.5 Q3 0.37
Q1 17.1 Q2 12.1 Q4 40.9 Q3 29.9
DsRed – Af
F
115 kDa - NOD2
118 kDa - NLRP3
45 kDa - Pro-casp1
31 kDa - Pro IL-1β
50 kDa - Tubulin-α
UT Af M.tb Af + M.tb
Control
UT Af M.tb Af + M.tb
Anakinra

**Supplementary Figure 7. Fungal-dependent cell death in neutrophils and the effect of infections on individual cell population in human whole blood.**

(A) Representative flow cytometry dot plots illustrating the gating strategy to identify individual population from human whole blood. (B) Representative dot plots and quantification bar plot for neutrophils survival percentage under different conditions. (C) Quantification of IL-1β positive neutrophil percentage from flow cytometry. (D) Stacked bar plot for infection status in neutrophils during single and coinfection. (E) Neutrophils survival percentage in untreated and anakinra pretreated whole blood quantified from flow cytometry live-dead stain (left panel), and cell death percentage quantified from LDH assay kit (right panel). (F) Percentage of monocyte to parental CD15- population. (G) Percentage of monocyte subtype to total monocyte (left panel), and fungal infection degree during single *A. fumigatus* and *A. fumigatus-M. tuberculosis* coinfection (right panel). (H) Percentage of other cells to parental population. Data are expressed as mean value ± SEM (*$p < 0.05$, **$p < 0.01$, ***$p < 0.001$, one way ANOVA analysis, biological replicates with technical triplicates).

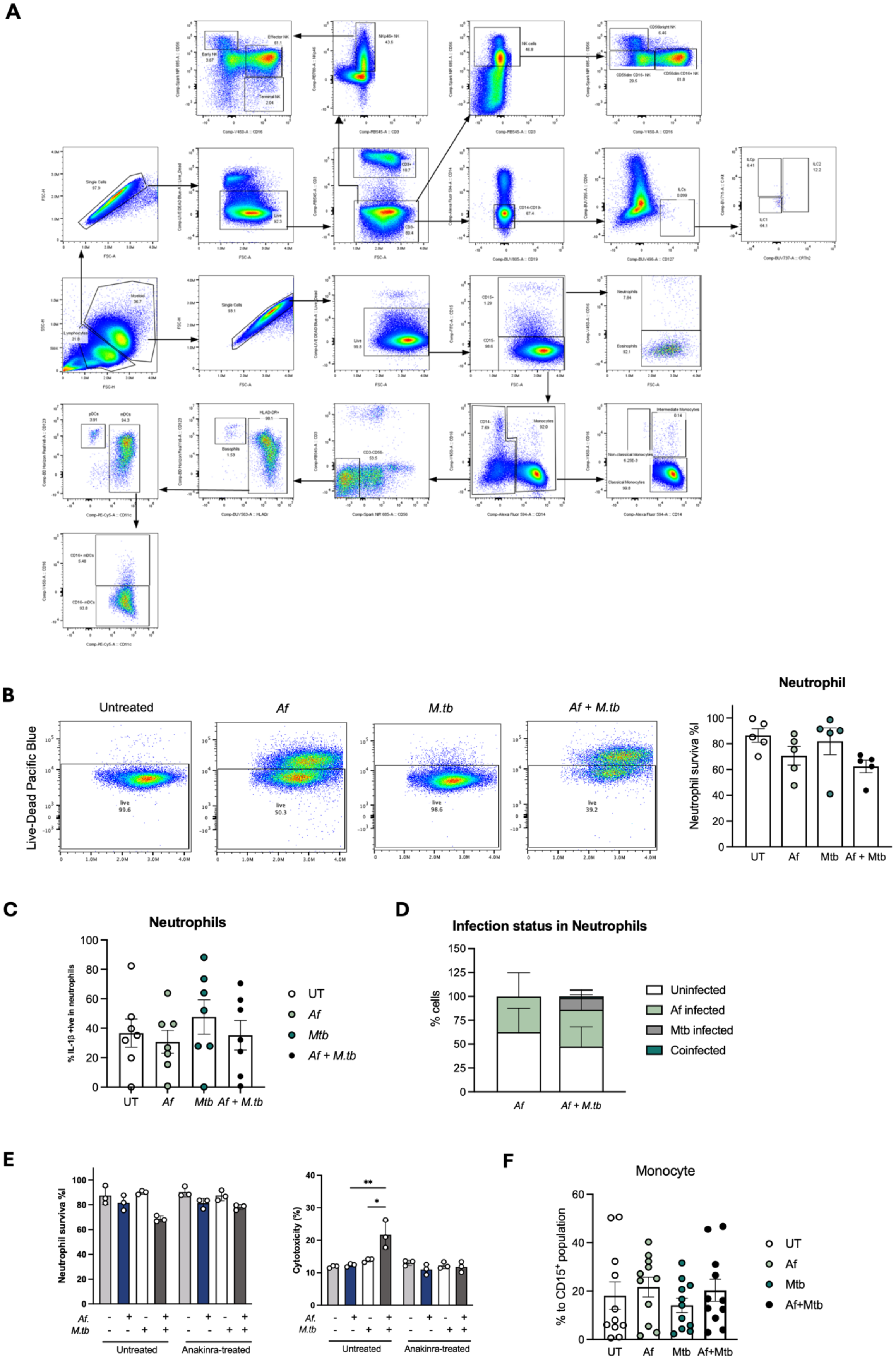

A
Comp-Spark NIR 685-A :: CD56
Comp-V450-A :: CD16
Early NK 3.67
Effector NK 61.1
Terminal NK 2.04
Comp-RB780-A :: NKp46
Comp-RB545-A :: CD3
NKp46+ NK 43.6
Comp-Spark NIR 685-A :: CD56
Comp-RB545-A :: CD3
NK cells 46.8
Comp-Spark NIR 685-A :: CD56
Comp-V450-A :: CD16
CD56bright NK 6.46
CD56dim CD16- NK 29.5
CD56dim CD16+ NK 61.8
FSC-H
FSC-A
Single Cells 97.9
Comp-LIVE DEAD Blue-A :: Live_Dead
FSC-A
Live 92.3
Comp-RB545-A :: CD3
FSC-A
CD3+ 18.7
CD3- 80.4
Comp-Alexa Fluor 594-A :: CD14
Comp-BUV805-A :: CD19
CD14-CD19- 87.4
Comp-BUV395-A :: CD94
Comp-BUV496-A :: CD127
ILCs 0.099
Comp-BV711-A :: C-Kit
Comp-BUV737-A :: CRTh2
ILCp 6.41
ILC2 12.2
ILC1 64.1
SSC-H
FSC-H
Myeloid 36.7
Lymphocytes 31.8
FSC-H
FSC-A
Single Cells 93.1
Comp-LIVE DEAD Blue-A :: Live_Dead
FSC-A
Live 99.8
Comp-FITC-A :: CD15
FSC-A
CD15+ 1.29
CD15- 98.6
Comp-V450-A :: CD16
FSC-A
Neutrophils 7.84
Eosinophils 92.1
Comp-BD Horizon RealYell-A :: CD123
Comp-PE-Cy5-A :: CD11c
pDCs 3.91
mDCs 94.3
Comp-BD Horizon RealYell-A :: CD123
Comp-BUV563-A :: HLADr
HLAD-DR+ 98.1
Basophils 1.53
Comp-RB545-A :: CD3
Comp-Spark NIR 685-A :: CD56
CD3-CD56- 53.5
Comp-V450-A :: CD16
Comp-Alexa Fluor 594-A :: CD14
CD14- 7.69
Monocytes 92.0
Comp-V450-A :: CD16
Comp-Alexa Fluor 594-A :: CD14
Intermediate Monocytes 0.14
Non-classical Monocytes 6.25E-3
Classical Monocytes 99.8
Comp-V450-A :: CD16
Comp-PE-Cy5-A :: CD11c
CD16+ mDCs 5.48
CD16- mDCs 93.8
B
Live-Dead Pacific Blue
Untreated
live 99.6
*Af*
live 50.3
*M.tb*
live 98.6
*Af + M.tb*
live 39.2
**Neutrophil**
Neutrophil surviva %l
0 20 40 60 80 100
UT
Af
Mtb
Af + Mtb
C
**Neutrophils**
% IL-1β +ive in neutrophils
0 20 40 60 80 100
UT
*Af*
*Mtb*
*Af + M.tb*
UT
*Af*
*Mtb*
*Af + M.tb*
D
**Infection status in Neutrophils**
% cells
0 25 50 75 100 125 150
*Af*
*Af + M.tb*
Uninfected
Af infected
Mtb infected
Coinfected
E
Neutrophil surviva %l
0 20 40 60 80 100
*Af.* - + - + - + - +
*M.tb* - - + + - - + +
Untreated
Anakinra-treated
Cytotoxicity (%)
0 10 20 30 40
**
*
*Af.* - + - + - + - +
*M.tb* - - + + - - + +
Untreated
Anakinra-treated
F
Monocyte
% to $CD15^+$ population
0 20 40 60
UT
Af
Mtb
Af+Mtb
UT
Af
Mtb
Af+Mtb

**G**

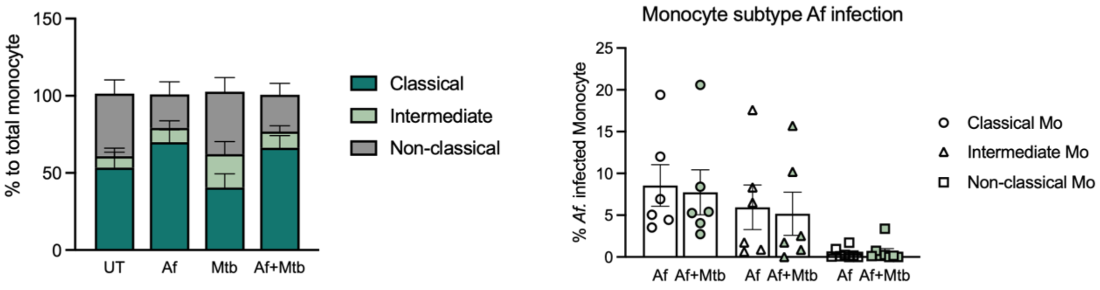

% to total monocyte
150
100
50
0
UT
Af
Mtb
Af+Mtb
Classical
Intermediate
Non-classical
Monocyte subtype Af infection
% Af. infected Monocyte
25
20
15
10
5
0
Af
Af+Mtb
Af
Af+Mtb
Af
Af+Mtb
Classical Mo
Intermediate Mo
Non-classical Mo


**H**

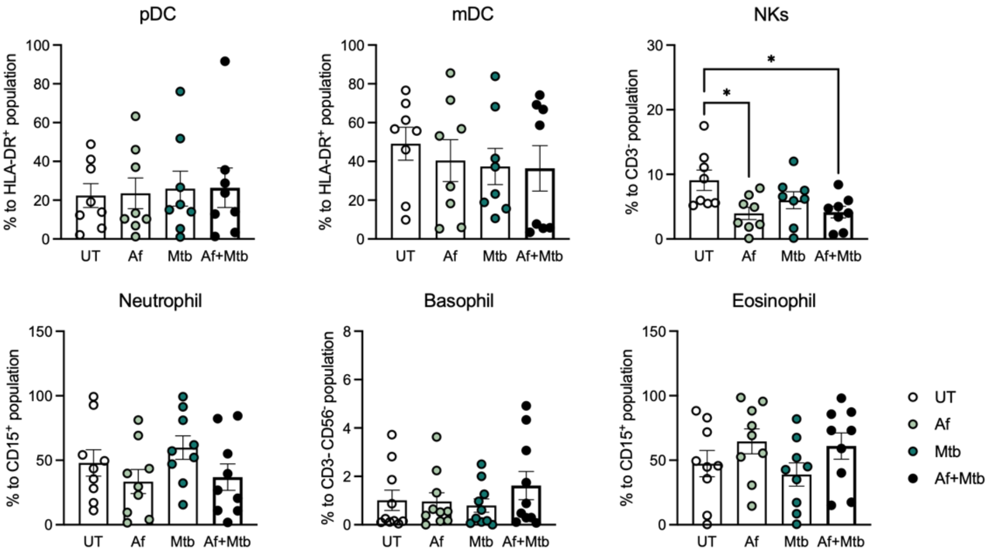

pDC
% to HLA-DR$^+$ population
100
80
60
40
20
0
UT
Af
Mtb
Af+Mtb
mDC
% to HLA-DR$^+$ population
100
80
60
40
20
0
UT
Af
Mtb
Af+Mtb
NKs
% to CD3$^-$ population
30
20
10
0
*
*
UT
Af
Mtb
Af+Mtb
Neutrophil
% to CD15$^+$ population
150
100
50
0
UT
Af
Mtb
Af+Mtb
Basophil
% to CD3- CD56$^-$ population
8
6
4
2
0
UT
Af
Mtb
Af+Mtb
Eosinophil
% to CD15$^+$ population
150
100
50
0
UT
Af
Mtb
Af+Mtb
UT
Af
Mtb
Af+Mtb
